# Causal perturbation of deep-brain reward-cue processing by low-intensity transcranial focused ultrasound in behaving animals

**DOI:** 10.64898/2026.12.08.772285

**Authors:** Min Gon Kim, Kai Yu, Ethan W. Herring, Sara E. Morrison, Bin He

## Abstract

Transcranial focused ultrasound (tFUS) permits non-invasive, precise neuromodulation of deep-brain regions, but whether it can interrogate deep-brain reward circuits underlying motivated behavior remains unclear. We investigated neuronal and behavioral effects of tFUS targeting the nucleus accumbens (NAc) or ventral tegmental area (VTA) with simultaneous NAc single-unit recordings and task-related behavioral assessment in freely moving rats. NAc- and VTA-targeted tFUS suppressed cue-guided reward-seeking behavior at shorter and longer pulse durations, respectively. Furthermore, higher acoustic pressure reversed NAc-targeted, but not VTA-targeted, tFUS effects from behavioral suppression to facilitation. Under suppressive conditions, stimulating either region reduced cue-evoked excitation in NAc neurons, but produced target-dependent effects on cue-evoked inhibition and associations between cue selectivity and neuronal suppression, alongside shared negative shifts in pairwise neuronal correlations. These findings reveal bidirectional behavioral modulation and convergent behavioral suppression through distinct neuronal responses, highlighting the potential of tFUS for non-invasive causal interrogation of deep-brain circuits in behaving animals.

## MAIN

The nucleus accumbens (NAc) is a central component of the brain’s reward circuitry^1–3^ that integrates inputs from the amygdala, prefrontal cortex (PFC), and ventral tegmental area (VTA), among other regions, to shape motivated behavior^4–9^. Within this circuitry, distinct populations of NAc neurons exhibit excitatory or inhibitory responses to reward-predictive cues, and these responses are associated with subsequent reward-seeking behavior^10–12^. As the major source of dopaminergic input to the NAc, the VTA contributes to reward-related learning and motivation, making the NAc and VTA distinct yet interconnected targets for investigating the neural mechanisms underlying cue-guided behavior^2,3,13,14^. Consistent with this central role, dysfunction of NAc-VTA circuitry has been implicated in neuropsychiatric disorders involving disrupted reward processing and motivation, including addiction and depression^13–17^. Therapeutic modulation of deep-brain reward circuits has been pursued using deep brain stimulation, which has shown efficacy in certain treatment-resistant neuropsychiatric disorders by delivering electrical stimulation to specific brain regions through surgically implanted electrodes^18–20^. However, the need for surgical implantation motivates the development of precise, non-invasive approaches for modulating deep-brain reward circuits^21,22^.

Low-intensity transcranial focused ultrasound (tFUS) enables non-invasive neuromodulation of deep brain structures with high spatial precision^23–25^. Prior studies have demonstrated electrophysiological and/or behavioral effects of tFUS across various stimulation targets and parameters^26–38^. Recent works have shown that NAc-targeted tFUS can modulate reward-related behavior and blood oxygenation level-dependent (BOLD) response measured using functional magnetic resonance imaging (fMRI) in humans, as well as behavioral responses in rodents; some studies have reported concurrent BOLD changes during stimulation, but none, to our knowledge, have resolved neuronal activity during reward-guided behavior^39–42^. Accordingly, how deep-brain tFUS might modulate reward-cue processing at the individual neuronal and behavioral levels, as assessed simultaneously during stimulation in freely moving subjects, is unknown. Moreover, whether and how these concurrent reward cue-related neural and behavioral responses depend on stimulation parameters and reward circuit target has yet to be investigated. Elucidating these effects could reveal whether perturbation of interconnected deep-brain reward circuits produces uniform or target-dependent neuronal responses and inform the development of target-specific neuromodulation strategies for disorders involving reward circuit dysfunction.

Here, we integrate a lightweight, wearable 64-element electronically steerable random-array tFUS platform with simultaneous intracranial single-unit recordings and task-related behavioral assessments to investigate how perturbations of the NAc or VTA influence neuronal reward-cue processing and reward-seeking behavior in freely moving rats performing a discriminative stimulus (DS) task. Previous studies have demonstrated that cue-evoked NAc neuronal activity during the DS task is closely associated with the probability and vigor of reward-seeking responses and is regulated, in part, by VTA dopaminergic signaling^4,10,12,14^. Building on these findings, we hypothesized that perturbations of these interconnected reward circuit nodes would produce target- and parameter-dependent effects on cue-guided behavior and associated NAc neuronal responses. Using pseudorandomly interleaved tFUS and control trials, we investigated the neuronal and behavioral consequences of targeted deep-brain tFUS across stimulation conditions by examining behavioral responses, single-neuron activity, and pairwise neuronal correlations.

## RESULTS

### Simultaneous deep-brain tFUS stimulation, single-unit recordings, and reward-associated behavioral measurement in freely moving rats

To investigate the neuronal and behavioral effects of deep-brain tFUS during reward cue-guided behavior, we developed an integrated platform combining a wearable ultrasound transducer, intracranial single-unit recordings, and reward-related behavioral measurements in freely moving rats (Fig. 1a-b). Specifically, the platform incorporated a lightweight 64-element random-array ultrasound transducer with a central opening to accommodate the intracranial electrode assembly, a flex circuit supporting 64 active transmit channels, and a custom holder with an integrated protective cap (Fig. 1b and Extended Data Fig. 1a-b). The electrical impedance characteristics of the transducer are shown in Supplementary Fig. 1. The array transducer enabled three-dimensional (3-D) electronic beam steering across deep-brain targets without repositioning the transducer, with steering performance validated by hydrophone measurements (Extended Data Fig. 1c and Supplementary Fig. 2a-d). Acoustic transmission measurements further characterized the effects of the skull and dental cement configuration, with the measured attenuation incorporated into estimates of peak-to-peak acoustic pressure after transmission through the skull and dental cement for subsequent *in vivo* stimulation (Extended Data Fig. 1d and Supplementary Fig. 2e). The integrated electrode assembly enabled simultaneous NAc single-unit recordings during active tFUS, while reward-related behavior was measured during the DS task (Fig. 1b). Together, this configuration enabled concurrent deep-brain perturbation, single-unit recordings, and reward-related behavioral measurement in freely moving animals.

**Fig. 1.**
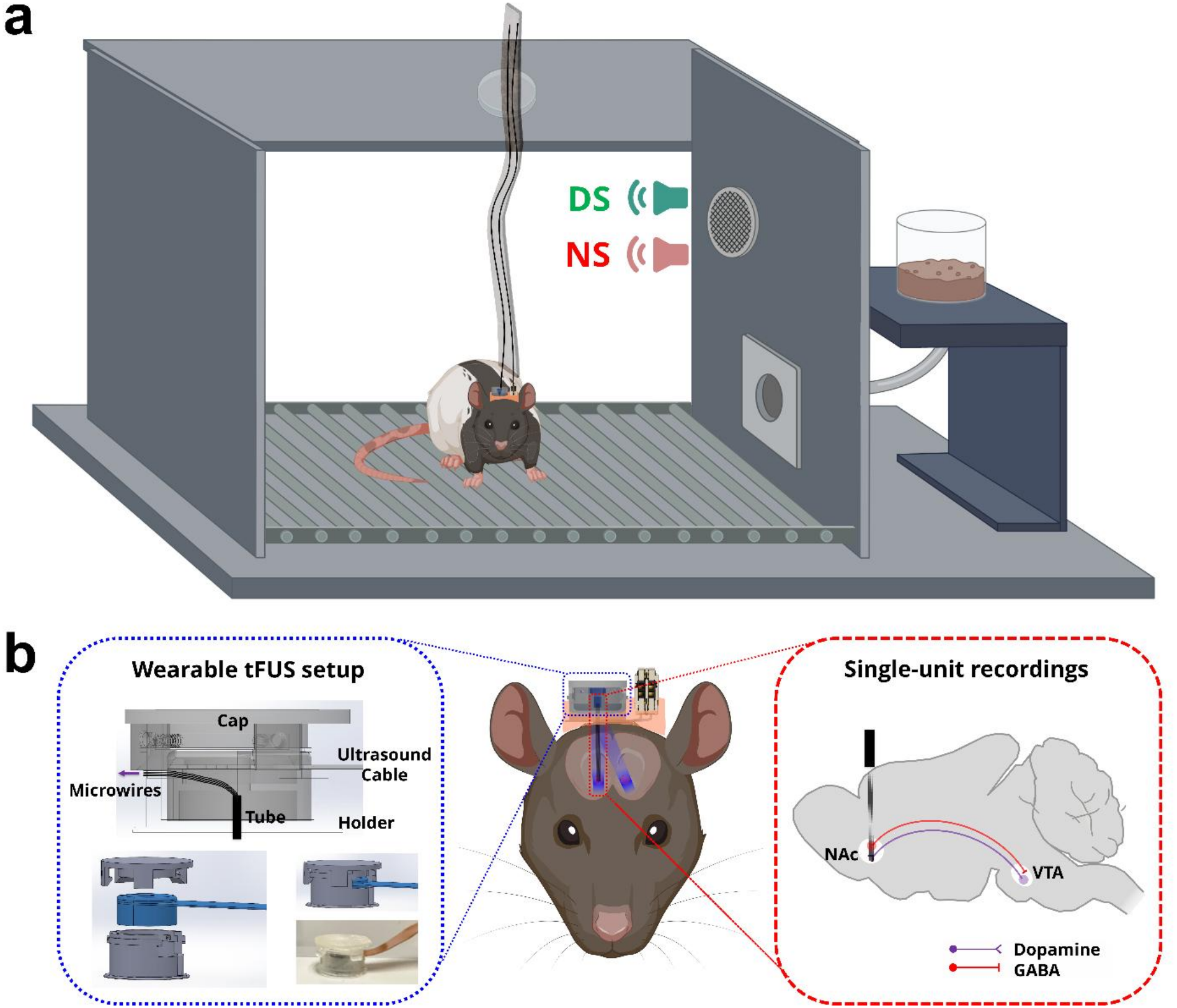
Integrated platform for simultaneous deep-brain transcranial focused ultrasound (tFUS), single-unit electrophysiological recordings, and reward-related behavioral assessment in freely moving rats. **a,** Schematic of the integrated experimental platform combining wearable tFUS stimulation, intracranial single-unit recordings, and behavioral assessment during a discriminative stimulus (DS) task. Rats performed a reward-guided task involving two auditory cues, a reward-predictive DS and a nonrewarded neutral stimulus (NS), while neuronal activity in the nucleus accumbens (NAc) was recorded during tFUS. b, Expanded schematic of the head-mounted configuration showing the wearable ultrasound transducer, custom-built transducer holder, and protective cap integrated with the intracranial electrode assembly. tFUS was applied to either the NAc or the ventral tegmental area (VTA) while simultaneously recording neuronal activity from the NAc.

### Behavioral characterization of reward-cue discrimination before tFUS

We next established baseline reward cue-related behavioral performance in freely moving animals. Rats were trained in the DS task in which two distinct auditory tones were presented in pseudorandom order (Fig. 2a). Within the 10-s DS cue, entry into the reward magazine resulted in delivery of a sucrose pellet, whereas magazine entry during the neutral stimulus (NS) had no programmed consequence (Fig. 2a-b). In order to distinguish cue-specific from nonspecific behavioral responding, we compared cue response latency to a pseudolatency, defined as the interval from an arbitrary time during the intertrial interval (10 s before cue onset) to the first subsequent magazine entry (Supplementary Fig. 3a). In early training sessions, animals responded to both cues and exhibited relatively short baseline pseudolatency, indicating less selective reward-seeking behavior. With continued training, DS response probability increased from approximately 77.5% on day 1 to 89.8% on day 4, while DS response latency decreased from approximately 4.62 s to 3.13 s (N = 12; Fig. 2c-d), consistent with progressive acquisition of DS cue-related behavior. Additionally, given that response probability and DS response latency may not be sufficient to specifically distinguish cue-specific responses from baseline reward-seeking behavior^43^, we quantified the performance index (PI), defined as the difference between baseline pseudolatency and DS cue-evoked response latency. Briefly, positive PI values indicate faster responding during the DS cue relative to baseline responding. Across training sessions, PI values progressively increased from approximately 0.28 on Day 1 to 3.21 by Day 4 (N=12; Fig. 2e), indicating increasing differentiation of DS-evoked responding from baseline behavior. In contrast, pre-cue baseline pseudolatency showed a modest but nonsignificant increase from approximately 5.24 s on Day 1 to 6.34 s on Day 4 (N=12; Supplementary Fig. 3b). Together, these findings demonstrate progressive acquisition of DS-guided reward-seeking behavior across training and establish the behavioral performance used as the baseline for subsequent tFUS experiments.

**Fig. 2.**
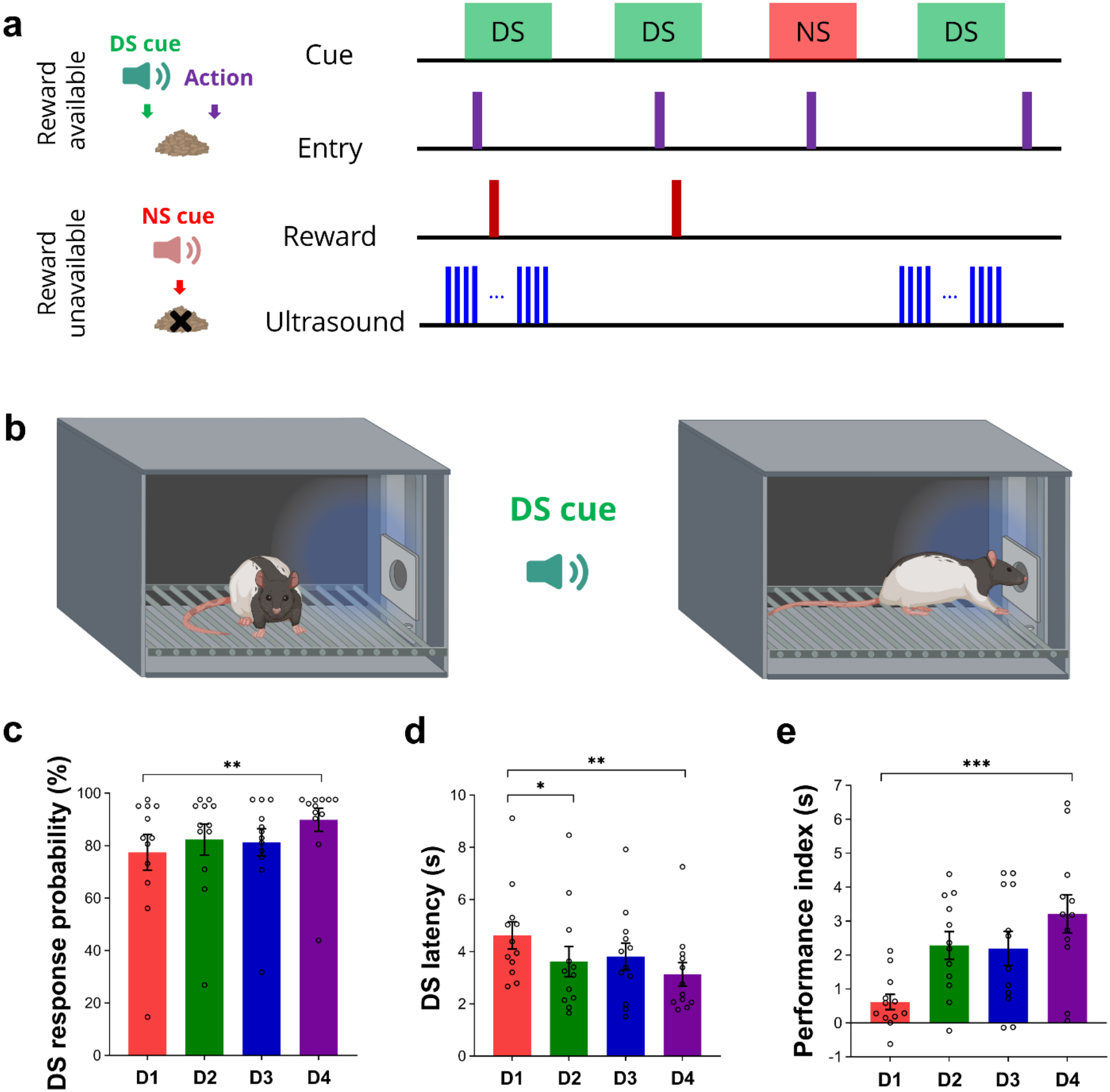
Acquisition of DS-guided reward-seeking behavior before tFUS experiments. **a**, Schematic of the DS task. During the 10-s reward-predictive DS cue, entry into the reward magazine triggered sucrose delivery; no reward was delivered if the rat did not enter the magazine. Magazine entries during the NS cue had no programmed consequences. DS and NS trials were presented in pseudorandom order. DS trials with and without tFUS and NS trials were pseudorandomly interleaved. During tFUS trials, stimulation was initiated 1 s before DS cue onset and continued for 8 s, terminating 7 s after DS cue onset. **b**, Schematic illustrating DS-guided approach behavior, in which trained animals entered the reward magazine in response to the reward-predictive DS cue to obtain sucrose. **c**, Significant increase in DS response probability across the first four training sessions (N = 12 rats). Individual points represent animals. Statistical comparisons were performed using the Friedman test; \*\**p* < 0.01. **d**, Significant reduction in DS cue response latency across training sessions (N = 12 rats). Individual points represent animals. Statistical comparisons were performed using the Friedman test; \**p* < 0.05; \*\**p* < 0.01. **e**, Significant increase in the performance index (PI) across training sessions, calculated as the difference between inter-trial interval pseudolatency and DS response latency (N = 12 rats). Positive PI values indicate faster magazine entry following DS cue presentation relative to baseline magazine-entry behavior. Individual points represent animals. Statistical comparisons were performed using the Friedman test; \*\*\**p* < 0.001.

### Pulse duration- and acoustic pressure-dependent modulation of cue-guided reward-seeking behavior through NAc-targeted tFUS

After establishing stable DS cue-specific responding, we investigated whether tFUS targeting the NAc, a key brain region involved in reward processing and motivated behavior^1–3^, could modulate reward-seeking behavior in trained and freely behaving rats. We applied bilateral tFUS with various stimulation parameters by alternately delivering ultrasound pulses to the left and right NAc, separated by a 1-ms interval required for ultrasound driving system operation (Fig. 3a-b). Building upon preliminary parameter-screening studies in a Pavlovian cue task (Supplementary Fig. 4a-b), we identified tFUS stimulation parameters associated with suppression of neuronal firing rates, including a center frequency of 1.2 MHz, a relatively low acoustic pressure of 150 kPa, a pulse repetition frequency (PRF) of 10 Hz - 40 Hz, a pulse duration (PD) of 100 µs, and an ultrasound duration (UD) equal to or shorter than the Pavlovian cue duration. Representative NAc single-unit responses to tFUS delivered at an acoustic pressure of 150 kPa, a PRF of 40 Hz, a PD of 100 µs, and a UD of 8 s are shown in Supplementary Fig. 5a-b.

**Fig. 3.**
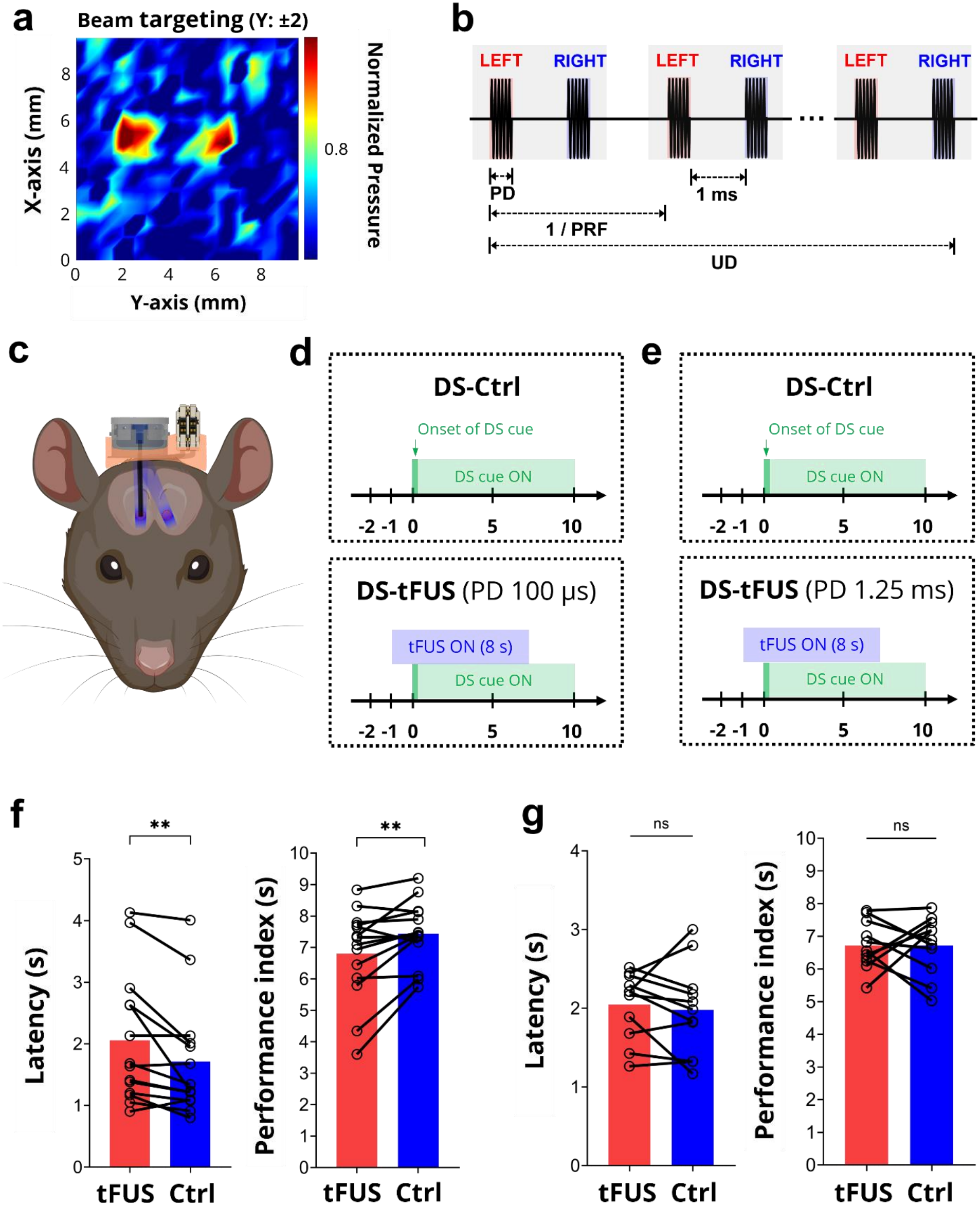
NAc-targeted tFUS suppresses DS-guided reward-seeking behavior in a stimulation parameter-dependent manner. **a,** Electronic beam-steering configuration for alternating bilateral stimulation and corresponding hydrophone measurements in free-water. To demonstrate representative beam-steering performance, the ultrasound beam was electronically steered between bilateral target locations displaced by ±2 mm along the y-axis. **b,** The tFUS stimulation paradigm was defined by acoustic pressure, pulse duration (PD), pulse repetition frequency (PRF) and ultrasound duration (UD). Bilateral stimulation was delivered alternately to the left and right target locations, with a 1-ms interval between sides required for system operation. **c**, Schematic of bilateral NAc-targeted tFUS with simultaneous intracranial single-unit recordings from the NAc. **d**, Trial timing for NAc stimulation using a PD of 100 µs (0.4% duty cycle) and interleaved control trials without tFUS. tFUS was initiated 1 s before DS cue onset and delivered for 8 s, spanning −1 to +7 s relative to DS cue onset (0 s). **e**, Trial timing for NAc stimulation using a PD of 1.25 ms (5% duty cycle) and interleaved control trials without tFUS. tFUS was delivered for 8 s, beginning 1 s before DS cue onset and ending 7 s after onset. **f**, NAc-targeted tFUS with a PD of 100 µs significantly increased DS response latency and reduced PI relative to control trials (N = 14 rats). Individual points represent animals, and lines connect paired measurements from the same animal. Statistical comparisons were performed using one-sided Wilcoxon matched-pairs signed-rank tests; \*\**p* < 0.01. **g**, DS response latency and PI did not differ significantly between control and tFUS trials using a PD of 1.25 ms (N = 11 rats). Each point denotes an individual animal, with connecting lines indicating within-animal comparisons. Statistical significance was assessed using one-sided Wilcoxon matched-pairs signed-rank tests; ns, not significant.

For the subsequent experiments using the DS task, each recording session included approximately 25 DS tFUS trials (DS trials paired with tFUS stimulation), 25 DS no-tFUS control trials (identical experimental configuration without ultrasound delivery), and 25 NS trials, interleaved in pseudorandom order. Under the inhibitory stimulation conditions shown in Supplementary Fig. 5a-b, applying bilateral NAc-targeted tFUS significantly suppressed reward-seeking behavior (Fig. 3c), represented by increased DS response latency and reduced PI relative to no-tFUS control trials (Fig. 3d and 3f). In contrast, response probability and pre-cue baseline pseudolatency did not significantly differ between conditions (Extended Data Fig. 2a), indicating that stimulation primarily affected response timing rather than response likelihood or pre-cue baseline behavior.

To assess PD-dependent effects, we tested a longer PD of 1.25 ms (5% duty cycle) while keeping all other stimulation parameters constant (Fig. 3e). In contrast to the shorter PD condition (100 µs), stimulation at 1.25 ms PD produced no significant differences between DS tFUS and no-tFUS control trials in response latency, PI, response probability, and pre-cue baseline pseudolatency (Fig. 3g and Extended Data Fig. 2b). Thus, NAc-targeted tFUS suppressed cue-guided responding specifically under the 100 µs PD condition, whereas no significant behavioral effects were detected at 1.25 ms PD, supporting PD-dependent sensitivity within the tested parameter range.

Having identified PD-dependent behavioral effects, we next investigated the influence of acoustic pressure on cue-guided reward-seeking behavior. At a higher acoustic pressure of 350 kPa, NAc-targeted tFUS facilitated cue-guided responding, contrasting with the behavioral suppression observed at 150 kPa under otherwise identical stimulation conditions (Extended Data Fig. 2c). Specifically, under this condition, DS response latency was significantly decreased relative to no-tFUS control trials, whereas response probability, PI, and pre-cue baseline behavior were unaffected. These findings demonstrate that NAc-targeted tFUS can bidirectionally modulate reward-seeking behavior in an acoustic pressure-dependent manner.

We further examined whether stimulation effects persisted into neighboring unstimulated trials by comparing DS no-tFUS trials immediately preceding and following DS tFUS trials (Supplementary Fig. 6a). Response latency, PI, response probability, and pre-cue baseline pseudolatency did not significantly differ between these control trials (Supplementary Fig. 6b-e), providing no evidence of carryover effects on these behavioral measures in adjacent unstimulated trials.

### Suppression of cue-evoked excitation and enhancement of cue-evoked inhibition in NAc neurons by NAc-targeted tFUS

Our behavioral findings demonstrated that bilateral NAc-targeted tFUS bidirectionally modulated reward cue-related behavior under specific PD and acoustic pressure conditions. We therefore next investigated the neuronal responses associated with this behavioral suppression using intracranial NAc single-unit recordings during the DS task. We first characterized DS cue-evoked activity at the individual-neuron and population average levels. Following DS cue onset, distinct populations of NAc neurons exhibited cue-evoked excitation or inhibition, consistent with previous reports describing NAc neuronal responses associated with the initiation of reward-seeking behavior^11,12,44,45^. In cue-excited neurons, baseline-normalized firing activity (Z-score) showed a robust increase following DS cue onset, with the corresponding trial-by-trial heatmap illustrating the temporal dynamics of neuronal responses across individual trials (Fig. 4a and Extended Data Fig. 3a). Consistent with these patterns, firing rates were significantly increased during the cue period relative to the pre-cue baseline period (Fig. 4b and Extended Data Fig. 3b).

**Fig. 4.**
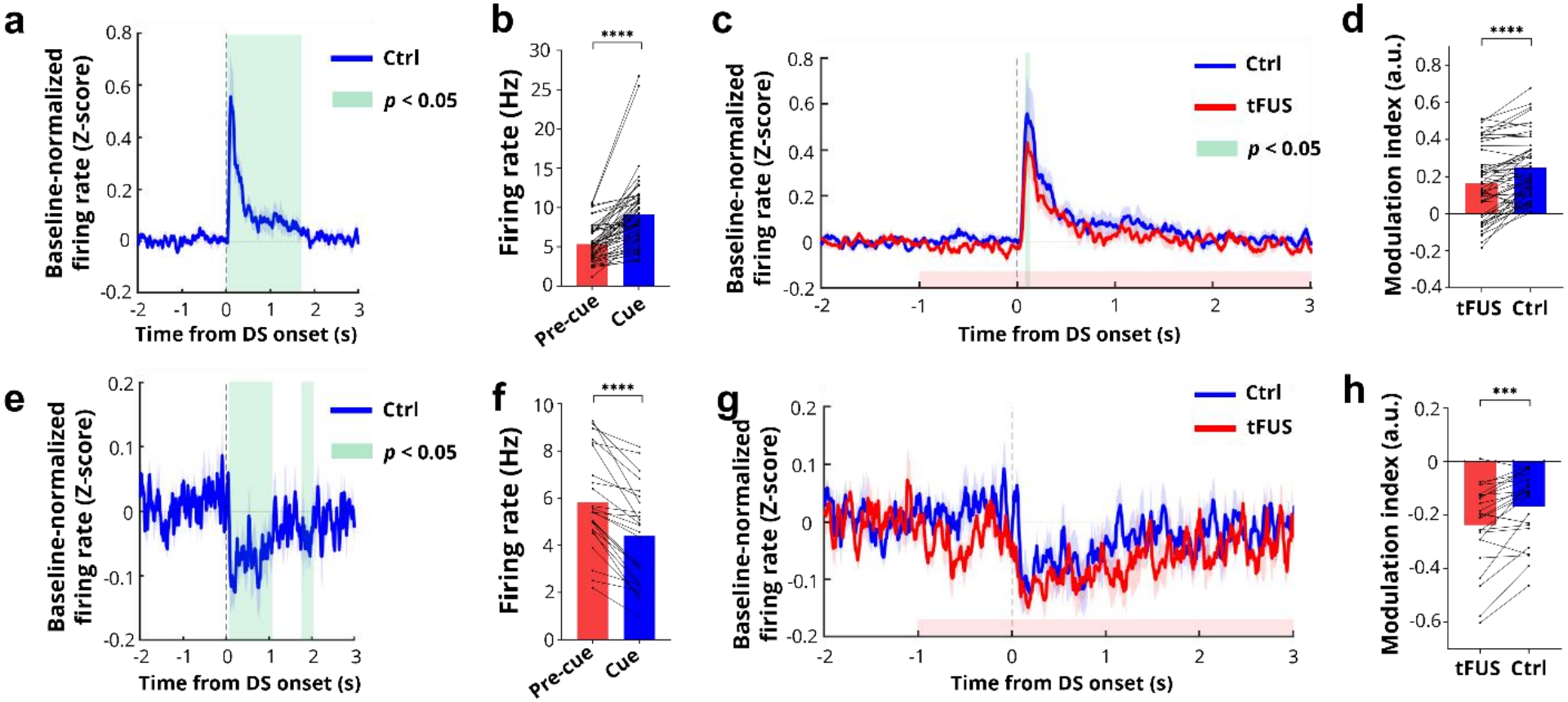
NAc-targeted tFUS modulates cue-excited and cue-inhibited NAc neurons. **a,** Mean Z-scored firing activity of cue-excited NAc neurons aligned to DS cue onset showed a significant increase relative to the pre-cue baseline during control trials. Green-shaded intervals indicate significant deviations from the pre-cue baseline, as assessed using two-sided one-sample t-tests with Benjamini–Hochberg false discovery rate (FDR) correction for multiple comparisons (FDR-adjusted *p* < 0.05; n = 53 cue-excited neurons). **b,** Cue-evoked firing rates of cue-excited neurons were significantly higher than those during the pre-cue baseline in control trials. Individual points represent neurons, with lines connecting paired measurements from the same neuron (n = 53 cue-excited neurons). Statistical significance was assessed using one-sided Wilcoxon matched-pairs signed-rank test. **c,** Mean Z-scored firing activity of cue-excited neurons during control and NAc-targeted tFUS trials, showing suppression of cue-evoked excitation by tFUS. The red box indicates the sonication period; shading represents the standard error of the mean (s.e.m.). Green-shaded intervals indicate significant differences between control and tFUS conditions, as determined using linear mixed-effects models with Benjamini–Hochberg FDR correction for multiple comparisons (FDR-adjusted *p* < 0.05; n = 53 cue-excited neurons). **d,** Modulation index (MI) of cue-excited neurons was significantly reduced during tFUS trials relative to control trials. Each point denotes an individual neuron, and connecting lines indicate within-neuron comparisons (n = 53 cue-excited neurons). Paired comparisons were performed using one-sided Wilcoxon matched-pairs signed-rank test. **e,** Mean Z-scored firing activity of cue-inhibited NAc neurons aligned to DS cue onset decreased significantly relative to the pre-cue baseline during control trials. Green shading denotes time intervals of significant cue-evoked inhibition relative to baseline, identified using two-sided one-sample t-tests with Benjamini–Hochberg FDR correction for multiple comparisons (FDR-adjusted *p* < 0.05; n = 24 cue-inhibited neurons). **f,** Cue-evoked firing rates of cue-inhibited neurons were significantly lower than pre-cue baseline firing rates during control trials. Points indicate individual neurons, with paired firing rates connected by lines (n = 24 cue-inhibited neurons). Differences were evaluated using one-sided Wilcoxon matched-pairs signed-rank test. **g,** Mean Z-scored firing activity of cue-inhibited neurons during control and NAc-targeted tFUS trials, showing a modest but statistically nonsignificant enhancement of cue-evoked inhibition during tFUS. The sonication period is indicated by the red box, and shaded areas denote the s.e.m. **h,** MI of cue-inhibited neurons was significantly lower during tFUS than during control trials. Individual neuronal MI values are shown as points, with lines linking measurements from the same neuron across conditions (n = 24 cue-inhibited neurons). Statistical comparison between conditions was performed using one-sided Wilcoxon matched-pairs signed-rank test. In all panels, \*\*\**p* < 0.001; \*\*\*\**p* < 0.0001.

We then examined whether NAc-targeted tFUS modulated these cue-evoked excitatory responses during reward-guided behavior. Example single-unit recordings showed suppressed cue-evoked excitation during tFUS trials (Extended Data Fig. 4a-b), consistent with the reduced population average baseline-normalized neuronal response across animals (Fig. 4c). Significant time intervals of reduced neuronal activity were identified using false discovery rate (FDR)-corrected statistical testing. In addition, trial-resolved heatmaps further indicated the temporal pattern of neuronal responses under no-tFUS and tFUS conditions, alongside the corresponding behavioral response latencies across animals (Extended Data Fig. 3c). To quantify tFUS-induced changes in the magnitude of cue-evoked neuronal activity, we calculated two baseline-corrected metrics: Δ cue modulation, defined as the difference in firing rate between cue and baseline periods, and modulation index (MI), which represents normalized cue-related changes in firing rate relative to baseline. Briefly, positive MI values indicate cue-evoked excitation, values near zero indicate weak cue responsiveness, and negative values indicate cue-evoked inhibition. Both measures were significantly reduced during tFUS trials compared with no-tFUS control trials (Fig. 4d and Extended Data Fig. 3d), demonstrating significant attenuation of cue-evoked excitation in individual NAc neurons.

Given the variation in cue-evoked responses across NAc neurons, we next examined cue-inhibited neurons to determine whether NAc-targeted tFUS modulated inhibitory cue responses. These neurons showed significantly reduced firing rates during the DS cue relative to the pre-cue baseline, as reflected in the baseline-normalized neuronal responses and corresponding trial-resolved heatmaps (Fig. 4e-f and Extended Data Fig. 3e-f). We found that tFUS increased cue-evoked inhibition, producing a reduction in firing rates during DS cue presentation compared with no-tFUS control trials (Fig. 4g-h and Extended Data Fig. 3g-h). Both cue modulation and MI significantly shifted toward more negative values (Fig. 4h and Extended Data Fig. 3h), supporting enhancement of cue-evoked inhibition by tFUS. Consistent with these findings, baseline-normalized activity across animals showed a modest enhancement of cue-evoked inhibition during tFUS, although this effect did not reach statistical significance (Fig. 4g). The corresponding trial-by-trial heatmaps further demonstrated the reduction in neuronal activity together with the behavioral response latencies across animals (Extended Data Fig. 3g).

### Suppression of reward-seeking behavior by VTA-targeted tFUS at a longer PD

Having demonstrated that NAc-targeted tFUS suppresses DS cue-guided reward-seeking behavior and cue-related NAc neuronal responses, we next investigated whether targeting the VTA, a major source of dopaminergic input to the NAc that contributes to reward processing and motivated behavior^2,3,13,14^, could modulate behavior during the DS task. Unlike NAc stimulation, VTA-targeted tFUS using a longer PD of 1.25 ms (5% duty cycle) significantly suppressed DS cue-guided reward-seeking behavior, as evidenced by increased response latency and reduced PI relative to no-tFUS control trials (Fig. 5b and 5d). Response probability and pre-cue baseline pseudolatency did not significantly differ between conditions (Extended Data Fig. 5a). By contrast, tFUS with the shorter PD of 100 µs (0.4% duty cycle; Fig. 5c), which effectively suppressed reward-seeking behavior during NAc-targeted stimulation, produced no significant changes in response latency, PI, and pre-cue baseline pseudolatency, although response probability was significantly increased (Fig. 5e and Extended Data Fig. 5b). Furthermore, behavioral responses to increased acoustic pressure also differed between the two targets. Increasing acoustic pressure from 150 kPa to 350 kPa during VTA-targeted tFUS did not produce the behavioral facilitation observed during NAc-targeted stimulation (Extended Data Fig. 5c). Together, these findings reveal distinct parameter sensitivities across the two reward circuit targets, with stimulation target shaping both the effective PD for behavioral suppression and the presence/absence of behavioral modulation in response to increased acoustic pressure.

**Fig. 5.**
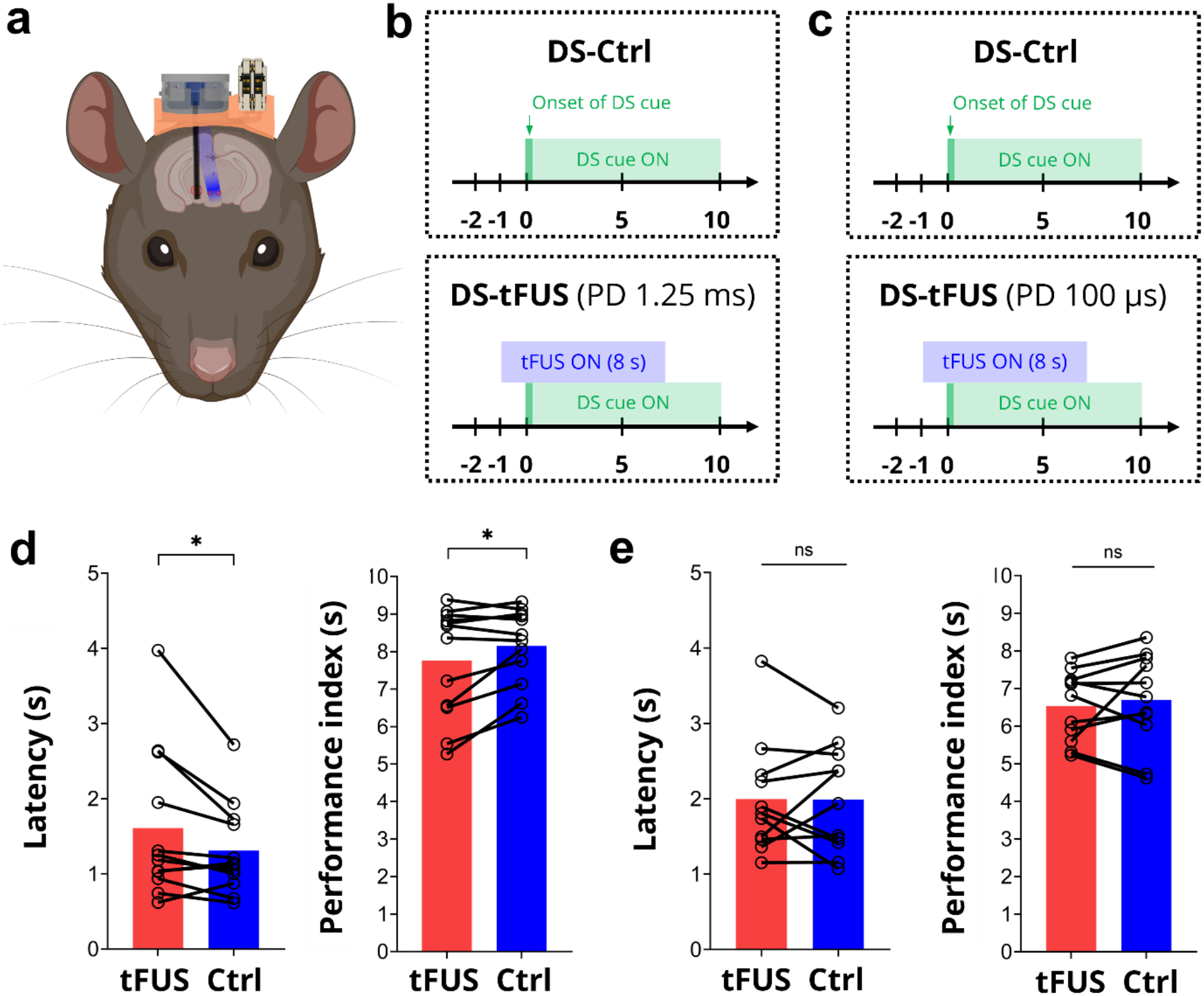
VTA-targeted tFUS suppresses cue-guided reward-seeking behavior with distinct stimulation parameter sensitivity. **a**, Schematic of VTA-targeted tFUS with simultaneous intracranial single-unit recordings from the NAc. **b**, Trial timing for VTA-targeted stimulation using a PD of 1.25 ms (5% duty cycle) and interleaved control trials without tFUS. tFUS was initiated 1 s before DS cue onset and delivered for 8 s, spanning −1 to +7 s relative to DS cue onset (0 s). **c**, Trial timing for VTA-targeted stimulation using a PD of 100 µs (0.4% duty cycle) and interleaved control trials without tFUS. tFUS was delivered over an 8-s period, beginning 1 s before DS cue onset and ending 7 s after onset. **d**, VTA-targeted tFUS with a PD of 1.25 ms significantly increased DS response latency and reduced PI relative to control trials (N = 12 rats). Individual points represent animals, and lines connect paired measurements from the same animal. Statistical comparisons were performed using one-sided Wilcoxon matched-pairs signed-rank test; \**p* < 0.05. **e**, Neither DS response latency nor PI differed significantly between tFUS trials using a PD of 100 µs and control trials (N = 11 rats). Each point denotes an individual animal, with connecting lines indicating within-animal comparisons. Statistical significance was assessed using one-sided Wilcoxon matched-pairs signed-rank test; ns, not significant.

### Preferential suppression of cue-evoked excitation in NAc neurons by VTA-targeted tFUS

Given the behavioral suppression observed with VTA-targeted tFUS at the longer PD, we next investigated cue-evoked NAc neuronal responses using simultaneous single-unit recordings to examine how upstream VTA stimulation modulated downstream NAc activity. In no-tFUS control trials from the VTA stimulation experiments, cue-excited NAc neurons showed a prominent increase in baseline-normalized activity following DS cue onset, with significantly elevated firing rates during the cue period relative to the pre-cue baseline (Fig. 6a-b). Trial-by-trial heatmaps further illustrated the temporal organization of these excitatory responses across DS trials (Extended Data Fig. 6a-b). We then examined whether these excitatory responses were modulated by VTA-targeted tFUS. Representative single-unit recordings demonstrated attenuated DS-evoked NAc excitation during VTA-targeted tFUS (Extended Data Fig. 7a-b). Consistent with these observations, averaged baseline-normalized responses across animals were significantly lower during tFUS than during no-tFUS control trials, with significant intervals identified after FDR correction (Fig. 6c). Corresponding heatmaps further demonstrated the temporal patterns of NAc neuronal activity alongside behavioral response latencies (Extended Data Fig. 6c). Quantitative analysis showed that both cue modulation and MI were significantly lower during VTA-targeted tFUS than during no-tFUS control trials (Fig. 6d and Extended Data Fig. 6d).

**Fig. 6.**
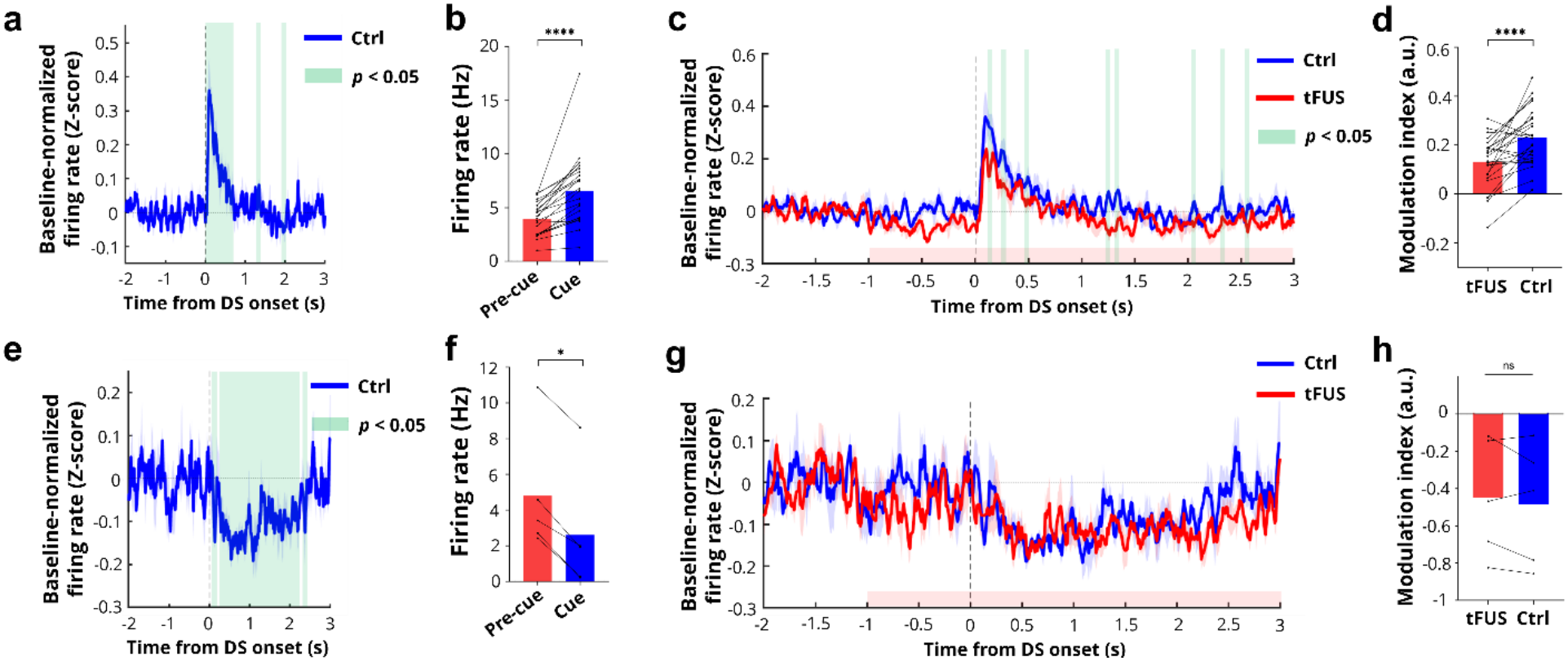
VTA-targeted tFUS preferentially suppresses cue-excited NAc neuronal responses. **a**, Mean Z-scored firing activity of cue-excited NAc neurons aligned to DS cue onset increased significantly relative to the pre-cue baseline during control trials. Green-shaded intervals indicate significant deviations from the pre-cue baseline, as assessed using two-sided one-sample t-tests with Benjamini–Hochberg FDR correction for multiple comparisons (FDR-adjusted p < 0.05; n = 25 cue-excited neurons). **b**, Cue-evoked firing rates of cue-excited neurons were significantly higher than pre-cue baseline firing rates during control trials. Individual points represent neurons, with lines connecting paired measurements from the same neuron (n = 25 cue-excited neurons). Statistical significance was assessed using one-sided Wilcoxon matched-pairs signed-rank test; \*\*\*\**p* < 0.0001. **c**, Mean Z-scored firing activity of cue-excited neurons aligned to DS cue onset during control and VTA-targeted tFUS trials, showing reduced cue-evoked excitation during stimulation. The red box indicates the sonication period, and shading represents the s.e.m. Green-shaded intervals indicate significant differences between control and tFUS conditions, identified using linear mixed-effects models with Benjamini–Hochberg FDR correction for multiple comparisons (FDR-adjusted *p* < 0.05; n = 25 cue-excited neurons). **d**, MI of cue-excited neurons was significantly reduced during tFUS trials relative to control trials. Each point denotes an individual neuron, with connecting lines indicating within-neuron comparisons (n = 25 cue-excited neurons). Paired measurements were compared using one-sided Wilcoxon matched-pairs signed-rank test; \*\*\*\**p* < 0.0001. **e**, Mean Z-scored firing activity of cue-inhibited NAc neurons aligned to DS cue onset decreased significantly relative to the pre-cue baseline during control trials. Green shading denotes time intervals of significant cue-evoked inhibition relative to baseline, determined using two-sided one-sample t-tests with Benjamini–Hochberg FDR correction for multiple comparisons (FDR-adjusted p < 0.05; n = 5 cue-inhibited neurons). **f**, Cue-evoked firing rates of cue-inhibited neurons were significantly lower than those during the pre-cue baseline in control trials. Points indicate individual neurons, with paired firing rates connected by lines (n = 5 cue-inhibited neurons). Differences were evaluated using one-sided Wilcoxon matched-pairs signed-rank test; \**p* < 0.05. **g**, Mean Z-scored firing activity of cue-inhibited neurons aligned to DS cue onset during control and VTA-targeted tFUS trials, showing no significant difference in cue-evoked inhibition between conditions. The red box delineates the sonication period, and shaded areas denote the s.e.m. (n = 5 cue-inhibited neurons). **h**, MI of cue-inhibited neurons did not differ significantly between control and tFUS trials. Individual neuronal MI values are shown as points, with lines linking measurements from the same neuron across conditions (n = 5 cue-inhibited neurons). Statistical comparisons between conditions were performed using one-sided Wilcoxon matched-pairs signed-rank test; ns, not significant.

We next determined whether VTA-targeted tFUS modulated cue-inhibited NAc neurons. Under the no-tFUS control condition, these neurons exhibited significantly reduced firing rates during the DS cue period relative to the pre-cue baseline (Fig. 6e-f and Extended Data Fig. 6e-f). In contrast to the tFUS-induced suppression of cue-excited neurons, cue-inhibited neuronal responses did not significantly differ between tFUS and no-tFUS control trials (Fig. 6g and Extended Data Fig. 6g), as further quantified by cue modulation and MI, neither of which showed significant differences between conditions (Fig. 6h and Extended Data Fig. 6h). Thus, VTA-targeted tFUS suppressed cue-evoked excitation without detectable changes in cue-evoked inhibition in NAc neurons, contrasting with the enhanced inhibitory responses observed following NAc-targeted stimulation.

### Target-dependent association between cue selectivity and neuronal suppression and shared changes in NAc pairwise activity during tFUS

Both NAc- and VTA-targeted tFUS suppressed DS cue-guided reward-seeking behavior and cue-evoked excitation in NAc neurons. However, their effects on cue-inhibited neurons differed, with NAc-targeted tFUS further increasing the magnitude of cue-evoked inhibition, whereas VTA-targeted tFUS produced no significant modulation. To further understand the neuronal effects of stimulating across these interconnected reward circuit regions, we examined the associations between cue selectivity and tFUS-induced neuronal suppression, as well as changes in coordinated NAc activity during NAc- and VTA-targeted tFUS. We first assessed neuronal selectivity for the reward-predictive DS cue relative to the NS cue. NAc neurons exhibited greater cue-evoked responses – both excitatory and inhibitory – to the DS than to the NS, demonstrating preferential neuronal responsiveness to the reward-predictive cue (Extended Data Fig. 8a-b). Given the variability in DS-versus-NS selectivity across neurons, we investigated whether the degree of DS selectivity was associated with the magnitude of tFUS-induced suppression of DS responses. Neurons exhibiting greater DS selectivity showed stronger suppression of DS responses during both NAc- and VTA-targeted stimulation, with a weaker association during NAc stimulation (β = −0.11) than during VTA stimulation (β = −0.59; Fig. 7a). Importantly, a linear mixed-effects model revealed a significant interaction between stimulation target and DS selectivity (β = −0.48), indicating that this relationship between cue selectivity and neuronal suppression differed significantly between stimulation targets (Fig. 7b).

**Fig. 7.**
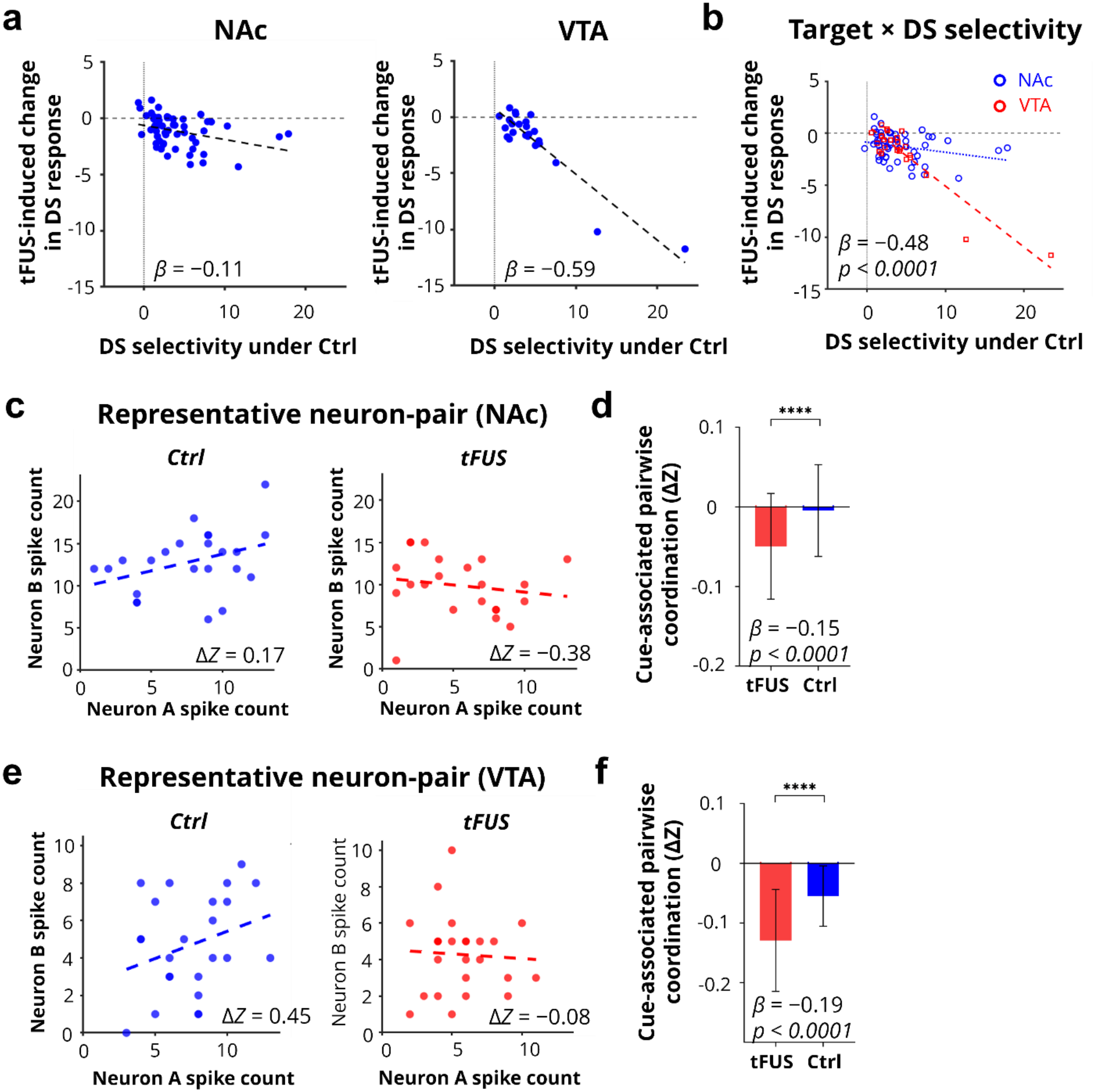
NAc- and VTA-targeted tFUS produce target-dependent single-neuron modulation and shared changes in cue-associated pairwise neuronal correlation. **a,** Relationship between DS cue selectivity during control trials and the tFUS-induced change in DS cue-evoked responses of individual NAc neurons during NAc- and VTA-targeted stimulation. Greater DS selectivity was associated with stronger suppression of cue-evoked responses, with a stronger association observed during VTA-targeted stimulation. b, Linear mixed-effects model comparing the relationship between DS cue selectivity and tFUS-induced neuronal modulation across stimulation targets. A significant target × DS-selectivity interaction indicated that the dependence of neuronal modulation on DS cue selectivity differed between stimulation targets (*β* = −0.48). c, Representative trial-to-trial relationship between the responses of two simultaneously recorded NAc neurons during the DS cue period under control and NAc-targeted tFUS conditions, a negative shift in cue-associated pairwise correlations (ΔZ) from 0.17 during control trials to −0.38 during tFUS trials. d, Cue-associated changes in pairwise neuronal correlation (ΔZ) during control and NAc-targeted tFUS trials, showing a significant negative shift during stimulation (*β* = −0.15; \*\*\*\**p* < 0.0001). **e**, Representative trial-by-trial covariation in DS cue-evoked responses between two simultaneously recorded NAc neurons during the control and VTA-targeted tFUS trials, a negative shift in cue-associated pairwise correlations (ΔZ) from 0.45 during control trials to −0.08 during tFUS trials. **f**, VTA-targeted tFUS induced a significant negative shift in cue-associated pairwise neuronal correlations (ΔZ) relative to control trials (*β* = −0.19; \*\*\*\**p* < 0.0001). Single-neuron analyses included n = 77 NAc neurons during NAc-targeted stimulation (53 cue-excited and 24 cue-inhibited) and n = 30 NAc neurons during VTA-targeted stimulation (25 cue-excited and 5 cue-inhibited). Pairwise correlation analyses included n = 290 neuronal pairs for NAc-targeted stimulation and n = 129 neuronal pairs for VTA-targeted stimulation. Linear mixed-effects models accounted for repeated observations within animals in the single-neuron analyses and within animals and neuronal pairs in the pairwise correlation analyses.

Beyond the modulation of individual NAc neurons, we examined whether tFUS also modulated coordinated activity among NAc neurons during reward-cue processing. We compared cue-associated changes in trial-to-trial pairwise correlations relative to the pre-cue baseline (ΔZ) between tFUS and no-tFUS control trials (Fig. 7c-f). Representative simultaneously recorded neuronal pairs illustrated shifts in cue-associated changes in pairwise correlations (ΔZ) from positive values during control trials to negative values during tFUS trials (Fig. 7c and 7e). Across all neuronal pairs, linear mixed-effects modeling revealed a significant negative shift in cue-associated pairwise correlations during NAc-targeted (β = −0.15; Fig. 7d) and VTA-targeted tFUS (β = −0.19; Fig. 7f) relative to control trials, indicating convergent changes in trial-to-trial relationships among NAc neurons across stimulation targets. Thus, NAc and VTA stimulation differed in how DS selectivity related to the suppression of individual neuronal responses, while producing shared directional changes in cue-associated pairwise activity.

### Distinct NAc neuronal activity patterns associated with behavioral nonresponse during tFUS and control trials

During these experiments, subjects were fully trained and exhibited high response rates, resulting in relatively few nonresponse trials and limiting systematic comparisons across animals. Nevertheless, occasional behavioral nonresponse during tFUS raises the question of whether response failure is associated with stimulation-induced neural modulation or spontaneous variability in cue-guided behavior. Since these possibilities cannot be distinguished from behavior alone, we compared cue-excited NAc neuronal activity across stimulation conditions and behavioral outcomes. Despite similar behavioral outcomes, nonresponse trials exhibited distinct temporal profiles of NAc activity between tFUS and control conditions (Extended Data Fig. 9a). Relative to control nonresponse trials, tFUS nonresponse trials showed greater activity immediately after cue onset, followed by reduced activity during the remainder of the cue. Thus, nonresponse during tFUS was not characterized by uniformly diminished cue-evoked activity, but by a distinct temporal pattern of NAc activity. This suggests that behavioral nonresponse during non-tFUS trials may result from disengagement with the task (e.g., due to distraction or satiety), given the minimal neuronal cue response, whereas nonresponse during tFUS trials may be associated with suppression of NAc neuronal activity involved in promoting behavioral responding to the cue.

We next compared nonresponse and response trials within the tFUS condition (Extended Data Fig. 9a-b). Nonresponse trials showed lower activity in cue-excited neurons during the pre-cue period, followed by a larger initial cue response and reduced activity during subsequent cue periods. Because the pre-cue difference emerged after tFUS onset but before DS presentation, NAc activity associated with subsequent behavioral outcomes may begin to diverge before cue onset, with distinct trajectories during cue processing. Together, these observations suggest that behaviorally similar response failures during tFUS and control trials can be accompanied by distinct NAc neuronal activity patterns, with tFUS-associated nonresponse also exhibiting a temporal activity profile distinct from that observed during trials with preserved behavioral responses.

## DISCUSSION

In this study, we demonstrate, for the first time to our knowledge, the capability to selectively perturb distinct nodes of deep-brain reward circuits using a wearable multi-element tFUS array transducer, while simultaneously recording intracranial single-unit activity and assessing reward-cue-guided behavior in freely moving animals. This approach enabled non-invasive modulation of neural activity and behavior without requiring implanted stimulation electrodes. Targeting either the NAc or VTA suppressed DS cue-guided reward-seeking behavior, with different effective pulse durations (PDs) for the two targets, indicating target-dependent sensitivity to tFUS stimulation parameters. At the single-neuron level, both NAc- and VTA-targeted tFUS suppressed cue-evoked excitation in NAc neurons, whereas NAc-targeted stimulation enhanced cue-evoked inhibition; meanwhile, VTA-targeted stimulation produced no detectable change in inhibitory responses. The relationship between neuronal DS selectivity and tFUS-induced suppression also differed between stimulation targets, although both conditions produced negative shifts in cue-associated pairwise neuronal correlations. Together, these findings demonstrate that non-invasive perturbation of spatially distinct nodes within an interconnected reward circuit can converge on suppression of cue-guided behavior while eliciting both shared and target-dependent changes in NAc neuronal activity.

The present study demonstrated the effects of tFUS on neural activity and behavior during stimulation in freely moving animals performing a reward-related task. By pseudorandomly interleaving DS tFUS, DS no-tFUS control, and NS trials within each session, we examined whether stimulation effects carried over to neighboring unstimulated trials. We found no detectable carryover effects in these trials (Supplementary Fig. 6), suggesting that the observed effects were primarily confined to stimulated trials under the present experimental paradigm. Importantly, this finding reduces the likelihood that responses during interleaved DS no-tFUS trials were influenced by residual effects of preceding stimulation, supporting their use as within-session controls. Although these results demonstrate the acute effects of tFUS on reward-related neural activity and behavior, future studies are needed to determine whether longer stimulation durations or repeated stimulation sessions can produce more persistent changes in reward circuit activity and behavior.

The behavioral effects of tFUS depended on both stimulation parameters and target location. A shorter PD of 100 µs (0.4% duty cycle) suppressed DS-guided behavior during NAc-targeted stimulation but not VTA-targeted stimulation, whereas a longer PD of 1.25 ms (5% duty cycle) was effective for the VTA but not the NAc. Target-dependent sensitivity was also observed for other stimulation parameters. Notably, increasing acoustic pressure from 150 kPa to 350 kPa under otherwise identical stimulation conditions shifted the behavioral effect of NAc-targeted tFUS from suppression to facilitation relative to no-tFUS control trials, whereas no comparable facilitation was observed with VTA-targeted stimulation. Furthermore, reducing the ultrasound duration (UD) from 8 s to 2 s while maintaining a PD of 100 µs and all other stimulation parameters eliminated the detectable behavioral suppression observed during NAc-targeted stimulation (Supplementary Fig. 7). Together, these findings demonstrate that the behavioral effects of tFUS depend on both target location and stimulation parameters, including PD, acoustic pressure, and UD, highlighting the importance of optimizing stimulation conditions for specific brain regions and behavioral paradigms.

At the neuronal level, NAc- and VTA-targeted tFUS produced distinct patterns of modulation across cue-responsive NAc neuronal populations, despite converging on suppression of DS cue-guided reward-seeking behavior. Stimulation of either target suppressed cue-evoked excitation in NAc neurons, whereas their effects on cue-inhibited neurons differed: NAc-targeted tFUS further increased cue-evoked inhibition, while VTA-targeted tFUS produced no detectable change. Previous studies have shown that both cue-excited and cue-inhibited NAc neurons encode reward prediction and multiple aspects of reward-seeking behavior, supporting their complementary roles in cue-guided motivation^11,12^. Furthermore, dopamine receptor blockade within the NAc attenuates cue-evoked excitation while largely sparing cue-evoked inhibition^44^, suggesting differential sensitivity of these neuronal populations to dopaminergic modulation. This finding is consistent with the limited response of cue-inhibited NAc neurons to VTA-targeted tFUS, given that the VTA provides a major dopaminergic input to the NAc. By combining targeted tFUS with single-unit recordings during reward-related behavior, our study provides new evidence that modulation of cue-responsive NAc neuronal populations depends on the stimulated reward circuit target. Specifically, direct NAc stimulation affected both cue-excited and cue-inhibited responses, whereas VTA stimulation predominantly suppressed cue-evoked excitation without detectable changes in cue-evoked inhibition. It should be noted, however, that statistical power was limited by the relatively small number of cue-inhibited neurons available for analysis in the VTA stimulation condition. The low prevalence of these neurons is consistent with a prior report that cue-inhibited neurons constitute approximately 20% of NAc neurons^12^. Accordingly, this apparent target-dependent difference should be interpreted with caution and warrants further investigation. Target-dependent modulation was also evident in the relationship between DS selectivity and neuronal responses to tFUS. Greater DS selectivity was associated with stronger suppression of DS cue-evoked responses during tFUS, with this relationship being substantially stronger for VTA-targeted than NAc-targeted stimulation. Notably, direct NAc stimulation modulated both cue-excited and cue-inhibited neurons while exhibiting a relatively weak association between DS selectivity and neuronal suppression. In contrast, the stronger association observed during VTA stimulation suggests that its downstream effects were more closely related to individual neurons’ selectivity for the reward-predictive cue. This interpretation is consistent with previous findings that dopamine contributes to the reward-predictive component of cue-evoked excitation in NAc neurons^44,46^. Together, these findings demonstrate that tFUS modulation of cue-responsive NAc neurons depends on the stimulation target, with the strength of neuronal suppression related to individual neurons’ DS selectivity, particularly during VTA-targeted stimulation.

At the level of pairwise neuronal activity, NAc- and VTA-targeted tFUS stimulation produced convergent effects, with both stimulation conditions inducing significant negative shifts in cue-associated pairwise correlations among NAc neurons. Pairwise correlations capture an aspect of neuronal activity distinct from mean cue-evoked firing rates, as trial-to-trial correlation can change independently of averaged neuronal responses. The observed negative shifts indicate changes in cue-associated trial-to-trial relationships among NAc neurons during tFUS relative to control trials. Notably, this shared effect occurred alongside target-dependent differences in single-neuron responses, indicating that stimulation of distinct reward circuit nodes can produce different effects on individual neurons while inducing similar directional changes in pairwise neuronal activity. Together, these findings demonstrate that tFUS-induced modulation of reward circuit activity extends beyond individual neuronal responses to encompass changes in coordinated activity among NAc neurons.

Recent human studies highlight the potential of non-invasive focused ultrasound stimulation to modulate deep-brain reward circuits. For example, Yaakub et al. demonstrated that NAc-targeted stimulation influenced reward-related behavior and NAc BOLD responses during a reinforcement learning task, with neural activity assessed by fMRI approximately 10-15 min after stimulation^39^. Other studies have reported behavioral effects or concurrent BOLD changes during NAc-targeted tFUS, but have not directly characterized neuronal activity during reward-guided behavior^40–42^. Our study extends these findings by simultaneously recording single-unit neuronal activity and assessing behavior during deep-brain tFUS in freely moving animals performing a reward-guided task. This approach enabled direct temporal alignment of behavioral changes with concurrent modulation of NAc neuronal activity. Both NAc- and VTA-targeted tFUS increased DS response latency and reduced PI under their respective effective stimulation conditions, while response probability and pre-cue baseline responding remained largely unchanged. These findings are more consistent with suppression of cue-guided reward-seeking behavior than with a generalized impairment in responding. Overall, the concurrent neuronal and behavioral measurements provide evidence that tFUS targeting distinct reward circuit nodes, using effective PDs of 100 µs for the NAc and 1.25 ms for the VTA, can perturb reward circuit activity and cue-guided behavior during stimulation.

The NAc and VTA are distinct but interconnected components of the mesolimbic reward circuit, suggesting that stimulating each target may influence NAc cue processing through different circuit mechanisms. Previous studies have shown that cue-evoked excitation and inhibition in the NAc represent functionally distinct aspects of reward-cue processing, both of which are associated with subsequent reward-seeking behavior^10,12^, providing a framework for interpreting the target-dependent neuronal effects. Direct NAc-targeted tFUS suppressed cue-evoked excitation while enhancing cue-evoked inhibition, indicating modulation of both major populations of cue-responsive NAc neurons. Together with the relatively weak association between DS selectivity and neuronal suppression, these findings may reflect modulation across functionally diverse NAc neurons rather than preferential engagement of neurons with greater DS selectivity. This pattern also differs from the preferential attenuation of cue-evoked excitation observed following local dopamine receptor blockade in the NAc^44^, suggesting that the effects of direct NAc stimulation may extend beyond neuronal responses sensitive to local dopamine receptor signaling.

In contrast, VTA-targeted tFUS suppressed cue-evoked excitation without producing detectable changes in cue-inhibited NAc neurons, with the magnitude of neuronal suppression showing a stronger association with DS selectivity. This pattern suggests that the downstream effects of VTA stimulation were more pronounced in NAc neurons exhibiting greater selectivity for the reward-predictive cue. These findings are consistent with recent evidence that manipulation of VTA dopamine neurons modulates a subset of NAc neurons^46^ and that dopamine receptor signaling differentially influences cue-excited and cue-inhibited NAc responses^44^. Thus, NAc- and VTA-targeted tFUS may engage distinct circuit mechanisms, despite producing convergent suppression of cue-evoked NAc excitation and cue-guided reward-seeking behavior.

Our findings establish a wearable, electronically steerable random-array tFUS platform that enables targeted deep-brain neuromodulation with simultaneous intracranial single-unit recordings and task-related behavioral assessments in freely moving animals, without requiring implanted stimulation electrodes. Using this platform, we demonstrate that NAc- and VTA-targeted tFUS converge on suppressing cue-guided reward-seeking behavior under distinct pulse-duration conditions. Increasing acoustic pressure shifted the effect of NAc-targeted tFUS from behavioral suppression to facilitation, an effect not observed with VTA-targeted stimulation. Under behaviorally suppressive conditions, both stimulation targets reduced cue-evoked excitation in NAc neurons while differentially modulating cue-evoked inhibition and the relationship between neuronal suppression and cue selectivity, alongside shared negative shifts in pairwise neuronal correlations. Together, these findings demonstrate that non-invasive perturbation of distinct nodes within interconnected reward circuits can produce convergent behavioral suppression and shared changes in pairwise neuronal activity, despite target-dependent differences in stimulation sensitivity and individual neuronal responses.

By integrating electronically steerable deep-brain neuromodulation with simultaneous single-unit electrophysiological recordings and task-related behavioral assessments, our platform establishes an experimental framework for causally investigating interconnected reward circuits at both neuronal and behavioral levels in freely moving animals. This approach may also facilitate the development of adaptive, non-invasive neuromodulation systems that integrate neural sensing with targeted ultrasound stimulation, with potential therapeutic applications for disorders involving reward circuit dysfunction, including addiction and depression.

## METHODS

### Subjects

All animal procedures were approved by the Institutional Animal Care and Use Committees of the University of Pittsburgh and Carnegie Mellon University, and were conducted in accordance with National Institutes of Health guidelines. Male and female Long-Evans rats were obtained from Charles River Laboratories with a body weight of 275 to 325 g. Animals were housed under a 12 h reversed light-dark cycle, with lights on at 7 pm, and experiments were conducted during the dark phase. Rats were acclimated to the housing facility for at least 5 days and gently handled for a minimum of two sessions before initiation of behavioral training. Food was available ad libitum until 2 days before behavioral training, after which rats were maintained on a mild food restriction of 15 g per day. Water remained available ad libitum throughout the study. Body weight was monitored regularly, and supplemental food was provided as needed to maintain at least 90% of each animal’s body weight before food restriction.

### Wearable ultrasound transducer and acoustic characterization

A lightweight 64-element wearable random-array ultrasound transducer (XDR184, Sonic Concepts, Bothell, WA, USA) was developed to deliver tFUS in freely moving rats with simultaneous intracranial electrophysiological recordings. The transducer incorporated a central opening to accommodate the electrode bundle, with 64 elements arranged in a random spatial configuration (Extended Data Fig. 1a) and a flex circuit supporting 64 active transmit channels (Extended Data Fig. 1b). Each element had a width of 0.7 mm along both the x- and y-axes and an element-to-element pitch of 0.8 mm. The outer and inner diameters of the acoustic aperture were 8 mm and 2 mm, respectively. The electrical impedance characteristics of the transducer are presented in Supplementary Fig. 1. The transducer was driven by a Vantage 64 ultrasound platform (Verasonics, Kirkland, WA, USA). To minimize voltage droop during ultrasound transmission, an external power supply (QPX600DP, Aim-TTi, Huntingdon, Cambridgeshire, UK) was connected to the Vantage system.

Acoustic fields were characterized using a custom *ex vivo* 3-D hydrophone mapping system consisting of a needle hydrophone (HNR500, Onda Corporation, Sunnyvale, CA, USA) mounted on a three-axis positioning stage (XSlide, Velmex, Inc., Bloomfield, NY, USA)^47,48^. To evaluate acoustic transmission under conditions representative of the *in vivo* experiments, additional measurements were performed with a skull and dental cement positioned between the transducer and hydrophone. Electronic beam-steering capability was characterized along the x-, y-, and z-axes, with a steering range of −7 to +7 mm along the x- and y-axes and up to 25 mm along the z-axis (Extended Data Fig. 1c-d and Supplementary Fig. 2a-e).

### *In vivo* tFUS targeting and stimulation

The *in vivo* experimental setup integrated the wearable ultrasound transducer with intracranial single-unit recordings in freely moving rats. During recordings, the transducer was head-mounted to enable unrestricted behavior during stimulation. A custom transducer holder and protective cap were developed and used to maintain stable transducer positioning while accommodating the electrode bundle and transducer alignment (Fig. 1b).

Since the amount and geometry of dental cement surrounding the implant varied across animals and could influence acoustic propagation, we established targeting procedures to determine the stimulation coordinates individually for each animal. Beam steering was adjusted along the x-, y-, and z-axes, and tFUS-induced electrical artifacts were used as an empirical indicator of beam alignment. Higher PRF and acoustic pressure settings were used to enhance artifact detectability, and the steering coordinates were determined based on the amplitude and spatial distribution of the recorded artifacts. These coordinates were subsequently used for tFUS delivery during behavioral and electrophysiological experiments.

tFUS stimulation paradigms were defined by acoustic pressure, PD, PRF, and UD (Fig. 3b). These parameters were systematically varied across experimental conditions to characterize parameter-dependent effects on cue-guided behavior and NAc neuronal activity. For bilateral stimulation, ultrasound pulses were delivered alternately to the two target locations, with a 1-ms interval between left- and right-sided sonications to accommodate system operation. The array was configured to electronically steer the ultrasound beam between ipsilateral and contralateral target locations (Fig. 3a-b). Hydrophone measurements in free-water showed beam steering to positions displaced by ±2 mm along y-axis (Extended Data Fig. 1c and Supplementary Fig. 2d).

### Behavioral apparatus, Pavlovian conditioning, and DS task

All behavioral training and recording sessions were conducted in standard operant chambers (Coulbourn Instruments, Whitehall Township, PA, USA) equipped with a house light, speaker and pellet dispenser positioned above a food magazine recessed into the chamber wall. Magazine entries and exits were detected using an infrared photodetector. Behavioral task events were controlled using Graphic State software (version 4.0, Coulbourn Instruments, Whitehall Township, PA, USA).

Rats for pilot experiments were trained using a Pavlovian conditioning procedure following previously described methods^46,49^. Before conditioning, rats underwent two daily magazine training sessions in which 50 sucrose pellets (45 mg, Bio-Serv, Flemington, NJ, USA) were delivered on a variable-time schedule with a mean interval of 60 s. During the second session, rats were also habituated to the recording apparatus. Animals subsequently completed seven daily Pavlovian conditioned approach training sessions, each comprising 25 trials separated by intertrial intervals drawn from a truncated exponential distribution with a mean of 60 s. On each trial, an 8 s cue consisting of lever extension and illumination of a cue light flashing at 5 Hz was presented together with a 1 s intermittent auditory signal at 3 kHz. At cue offset, the lever was retracted, the cue light was extinguished, and a sucrose pellet was delivered into the food magazine. Reward delivery was independent of the animal’s behavioral response.

For the main experiments, rats were separately trained on a modified DS task adapted from previously described procedures^12,43,44,45,50^. Two auditory cues were presented, consisting of a reward-predictive DS (3 kHz tone, intermittent at 10 Hz) and a nonrewarded NS (3 kHz tone, intermittent at 1 Hz). DS and NS trials were pseudorandomly interleaved throughout each session and separated by intertrial intervals selected at random from a range of 15-45 s. Each cue was presented for up to 10 s. Unlike previous versions of the DS task requiring an instrumental lever response, reward-seeking behavior was measured by entries into the reward magazine^43^. An entry during DS presentation was considered a behavioral response and resulted in delivery of a sucrose pellet. Entries during NS presentation had no programmed consequence, and the NS remained unrewarded. Entries occurring during the intertrial interval were recorded but had no programmed consequence.

Initial behavioral training took place prior to any surgical intervention. Subjects first underwent 2 sessions of magazine training as described above, followed by a minimum of 10 sessions of DS task training. For the first 4 sessions, intertrial intervals were randomly selected from a range of 15-30 s; in addition, the first cue presentation was always an extended DS of up to 30 s (or until a magazine entry occurred). Subsequent training sessions were identical to the task used during tFUS experiments except that equal numbers of DS and NS cues were presented (30-40 of each, pseudorandomly interspersed). Subjects met criteria for surgery when all rewards were consistently obtained in < 1 hr. After recovery from surgery, animals were retrained for 2-4 d on the same task, including at least one session of habituation to the headstage, prior to the initiation of tFUS targeting sessions and experiments.

Behavioral performance was quantified using magazine entry probability, cue response latency, intertrial interval pseudolatency, and PI. Magazine entry probability was defined as the proportion of cue presentations (DS or NS) with an entry during the 10 s cue period. Response latency was defined as the interval from cue onset to the first subsequent magazine entry; trials with no entry during the 10 s cue period were classified as nonresponses and assigned a null response latency. Response latency and PI were calculated only for trials with a valid magazine entry during DS presentation. To distinguish cue-guided response from ongoing magazine entry behavior, intertrial interval pseudolatency was calculated for each trial as the interval from a reference point 10 s before cue onset to the next magazine entry, with values bounded at 10 s (Supplementary Fig. 3a). PI was calculated on a trial-by-trial basis as intertrial interval pseudolatency minus cue-evoked response latency^43^, yielding values from −10 to +10 s. Positive PI values therefore indicated faster magazine entry following cue presentation relative to ongoing intertrial interval responding, providing a measure of cue-associated approach behavior.

### Intracranial electrode and transducer holder implantation

Following completion of behavioral training, rats underwent surgical implantation of electrode arrays for intracranial single-unit recordings from the NAc along with a custom-built transducer holder, using procedures adapted from previously described methods^45,46^. Custom electrode arrays were assembled from 16 Teflon-insulated tungsten microwires (A-M Systems). The microwires were configured as a loosely grouped bundle and individually trimmed to achieve impedances of 90 to 110 kΩ. The arrays were implanted at a fixed location to target the NAc core at AP +1.2 mm and ML ±1.6 mm relative to bregma and DV −7.0 mm relative to the skull surface. Rats were anesthetized with isoflurane at 4% for induction and 1% to 2% for maintenance and positioned in a stereotaxic apparatus. Following skull exposure, a craniotomy was made above the recording site, and the electrode array was lowered to the target coordinates. The transducer holder was positioned with its centerline aligned to the electrode bundle insertion site, providing a consistent spatial reference for subsequent placement of the wearable ultrasound transducer. Skull screws were inserted to stabilize the implant, and the electrode assemblies were secured using dental cement. This implant configuration allowed simultaneous intracranial electrophysiological recordings and tFUS delivery in freely moving rats. Following surgery, rats were allowed to recover for at least 7 days before electrophysiological recording and tFUS experiments.

### *In vivo* electrophysiological recordings and data analysis

#### Single-unit recordings

Electrophysiological signals were acquired using a multichannel acquisition processor (MAP) neurophysiology system (Plexon Inc., Dallas, TX, USA). Animals were connected to the recording system through a lightweight 16-channel headstage, allowing unrestricted movement within the operant chamber. Neural signals were bandpass-filtered from 220 Hz to 6 kHz, amplified 500-fold and digitized at 40 kHz. Candidate spikes were captured as 1.4 ms waveforms and manually sorted offline using principal-component-based clustering with visual assessment of spike waveform characteristics in Offline Sorter (Plexon Inc., Dallas, TX, USA). Units were retained for analysis when spike amplitudes exceeded 75 μV, the signal-to-noise ratio exceeded 2:1 and fewer than 0.1% of interspike intervals were shorter than 2 ms based on previously described procedures^12,46,49^. A total of 77 and 30 NAc neurons were included in the single-unit analyses of NAc- and VTA-targeted tFUS, respectively.

#### Single-unit spike analysis

NAc single-unit activity was recorded during the DS task with either NAc- or VTA-targeted tFUS. Spike-sorted units were analyzed using custom MATLAB scripts (MathWorks, Inc., Natick, MA, USA). Neural activity was aligned to DS cue onset, defined as time 0. Analyses were performed separately for stimulated DS trials and pseudorandomly interleaved DS trials without tFUS, which served as within-session controls. NS trials were included in analyses of cue selectivity. Cue-evoked firing-rate changes were calculated for each neuron as the difference between the mean firing rate during the first 1 s following DS cue onset (0-1 s) and the mean firing rate during a 1 s pre-cue baseline period from −2.01 s to −1.01 s relative to cue onset, defined as Δ *Firing rate* (*FR*) = *FR*_cue_ − *FR*_baseline_. Neurons were classified as cue-excited when Δ FR > 0 and cue-inhibited when Δ FR < 0. This minimally stringent classification was adopted to retain neurons with relatively weak cue responses during control trials, thereby allowing assessment of tFUS effects across a broad range of cue sensitivities.

#### Peristimulus time histograms (PSTHs) and normalization

PSTHs were generated from single-unit spike times using 10 ms bins aligned to DS cue onset. Firing rates were normalized for each neuron using the mean and standard deviation of firing rates during the pre-cue baseline period from −2.01 s to −1.01 s:

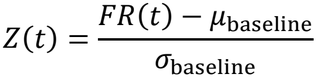

Population PSTHs were obtained by first averaging Z-scored firing rates across neurons within each animal and then averaging across animals, with each animal contributing equally to the population mean. For visualization, population traces were smoothed using a five-bin moving average. Heatmaps showed trial-resolved Z-scored activity averaged across neurons within each animal and then across animals, aligned to DS cue onset.

#### Cue-response quantification and classification

Cue-evoked activity was quantified during the first 1 s following DS cue onset (0-1 s), with baseline activity quantified from −2.01 s to −1.01 s. Δ cue modulation was calculated as:

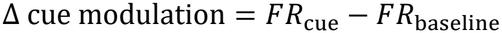

and the MI as:

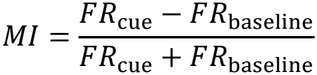

Cue and baseline firing rates were compared at the trial level using a one-sided Wilcoxon matched-pairs signed-rank test. Δ cue modulation and MI were calculated separately for tFUS and control DS trials and compared within neurons. Time-resolved differences in Z-scored firing rates between stimulation conditions were assessed using linear mixed-effects models with FDR correction for multiple comparisons.

#### DS selectivity and tFUS-induced neuronal modulation

To determine whether neuronal sensitivity to tFUS was associated with DS selectivity, baseline-corrected firing rate changes were calculated separately for control DS, tFUS DS and NS trials using the cue and baseline windows defined above:

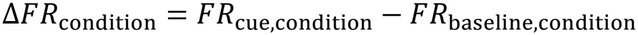

DS selectivity was then quantified as:

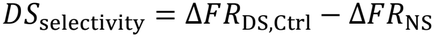

and the tFUS-induced change in DS response as

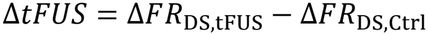

The relationship between DS selectivity and tFUS-induced neuronal modulation was assessed using a linear mixed-effects model with DS selectivity, stimulation target and their interaction as fixed effects and animal identity as a random intercept:

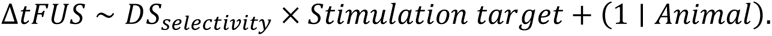

The DS selectivity × Stimulation target interaction was used to determine whether the relationship differed between NAc- and VTA-targeted stimulation.

#### Pairwise neuronal correlation analysis

Trial-to-trial pairwise correlations were calculated between simultaneously recorded NAc neurons separately during the pre-cue baseline and DS cue periods. For each neuronal pair, Pearson correlation coefficients were calculated across trials using firing rates within each analysis window, separately for tFUS and control conditions. Correlation coefficients were transformed using Fisher *r*-to-*z* transformation:

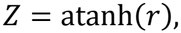

Cue-associated changes in pairwise correlations were calculated as:

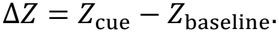

Differences in ΔZ between tFUS and control conditions were assessed using linear mixed-effects models to account for repeated observations within animals and neuronal pairs. NAc- and VTA-targeted stimulation datasets were analyzed separately to quantify the effects of each stimulation target.

### Statistical analysis

Statistical analyses were performed using GraphPad Prism (GraphPad Software, San Diego, CA, USA) and custom MATLAB scripts (MathWorks, Inc., Natick, MA, USA). Data are reported as mean ± s.e.m. Friedman tests were used to compare behavioral performance across training sessions, and Wilcoxon matched-pairs signed-rank tests were used for paired comparisons between tFUS and control conditions, including Δ cue modulation and MI, as appropriate. One-sided Wilcoxon matched-pairs signed-rank tests were used for prespecified comparisons of behavioral and neuronal responses during the DS task, based on directional hypotheses informed by preliminary Pavlovian experiments. Linear mixed-effects models were used to assess stimulation effects while accounting for repeated observations, including analyses of individual neuronal responses, the relationship between DS selectivity and tFUS-induced neuronal modulation across stimulation targets, and cue-associated pairwise correlations (ΔZ). For pairwise correlation analyses, stimulation condition was included as a fixed effect, with animal and neuronal pair identities as random intercepts. For time-resolved analyses of neuronal responses during control trials, significant deviations in Z-scored firing rates from the pre-cue baseline were assessed using two-sided one-sample t-tests against zero. Time-resolved differences in Z-scored firing rates between control and tFUS conditions were assessed using linear mixed-effects models, with stimulation condition included as a fixed effect and animal-specific random intercepts and slopes. Unsmoothed responses were averaged within non-overlapping 30 ms windows for the time-resolved linear mixed-effects analyses. For both time-resolved statistical analyses, *p* values were corrected across time windows using the Benjamini-Hochberg FDR procedure. Models were fitted using restricted maximum likelihood estimation, except for time-resolved analyses, which used maximum likelihood estimation.

## Ethics declarations

## Data availability

The data supporting the conclusions of this study are provided in the paper and supplementary materials. Additional data will be made available at a public repository when the paper is accepted. Supplemental digital content associated with this article can be found online.

## Code availability

The custom MATLAB scripts will be made available at a public repository when the paper is accepted.

## Contributions

B.H., S.E.M., and K.Y. designed the study. K.Y. developed the wearable transducer. K.Y. and M.G.K. performed hydrophone calibration and established procedures for transducer holder placement. E.W.H. and S.E.M. performed electrode and transducer holder implantation surgeries and behavioral training. M.G.K. established the tFUS targeting procedures. K.Y., M.G.K. and E.W.H. collected Pavlovian conditioning data, and M.G.K., E.W.H., and S.E.M. collected DS task data. M.G.K., S.E.M., and E.W.H. performed spike sorting of intracranial single-unit recordings. M.G.K. analyzed the behavioral and intracranial electrophysiological data. M.G.K. wrote the original manuscript draft and prepared the visualizations. B.H., S.E.M., and K.Y. reviewed and edited the manuscript. B.H. and S.E.M. supervised the study.

## Acknowledgments

This work was supported in part by NIH Grants NS131069, NS124564, AT013779, NS127849, and NS096761. The authors thank Kyle Morrison from Sonic Concepts, Inc. for providing consultation in customizing the wearable ultrasound array transducer. The authors also thank Mila McGrosky from University of Pittsburgh for contributing to behavioral training and surgeries. Some cartoons in figures and supplementary figures were created with BioRender.com.

## Extended Data Figures

**Extended Data Fig. 1.**
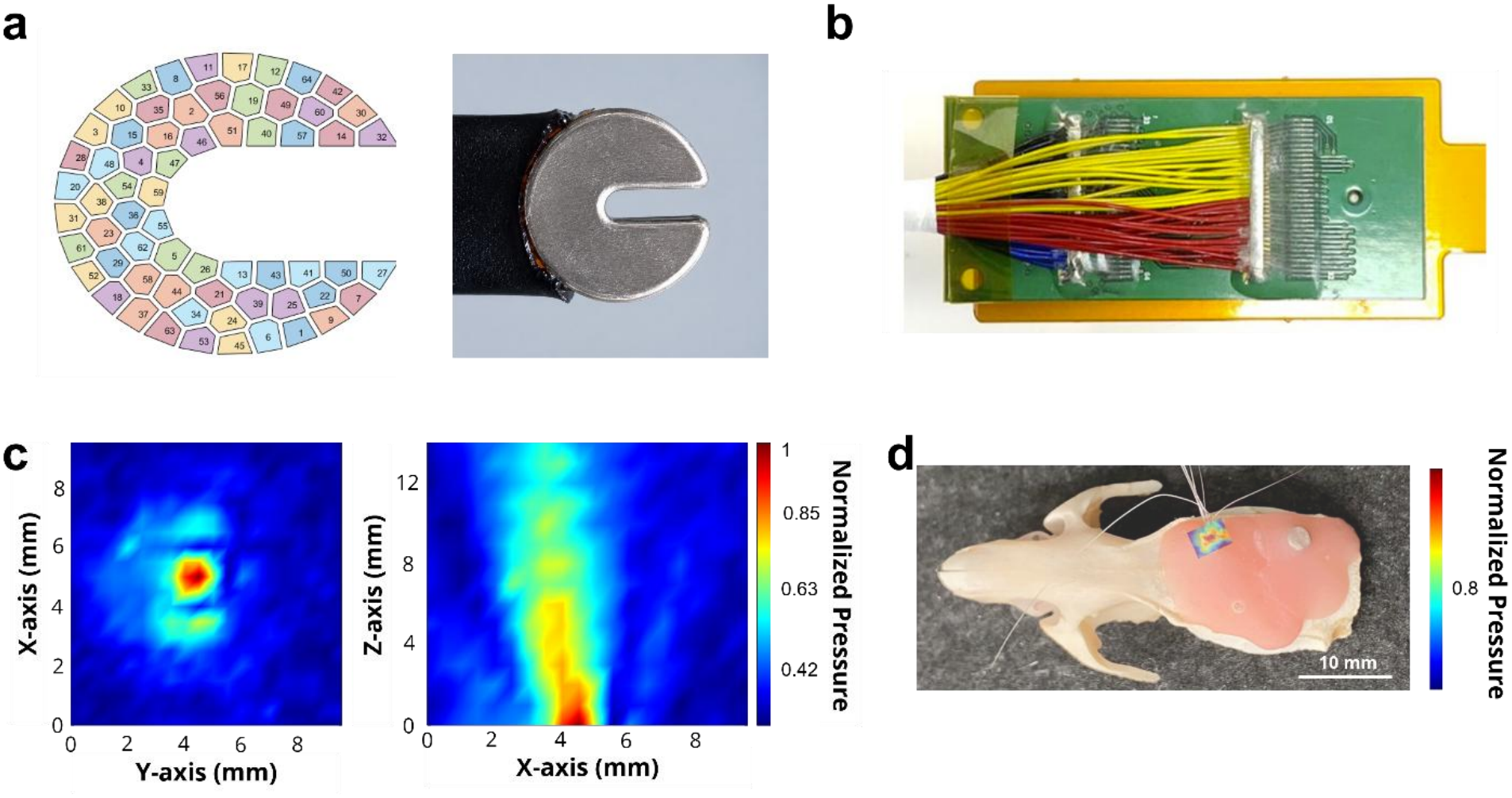
Wearable 64-element ultrasound array transducer. **a**, Element layout and photograph of the 64-element random array ultrasound transducer with a central opening to accommodate the intracranial recording electrode. **b**, Flex circuit assembly for 64 active transmit channels. **c**, Representative acoustic pressure distributions measured in free water in the transverse and axial planes. **d**, Experimental setup for acoustic characterization through the implanted preparation and a representative acoustic pressure distribution obtained under this condition.

**Extended Data Fig. 2.**
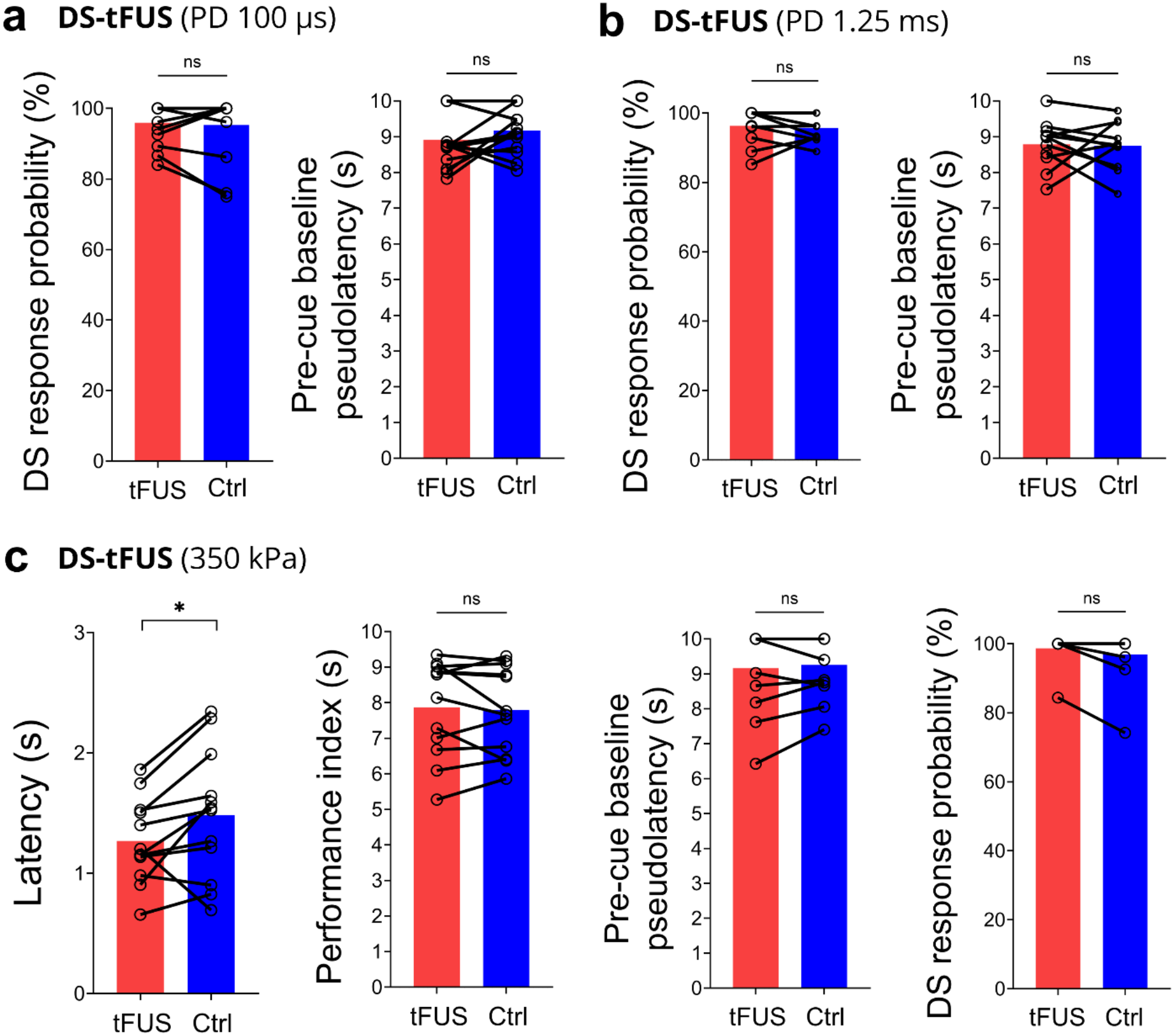
Additional behavioral measures and acoustic pressure-dependent behavioral effects of NAc-targeted tFUS. **a**, DS cue response probability and pre-cue baseline pseudolatency during pseudorandomly interleaved control trials without tFUS and NAc-targeted tFUS trials using a PD of 100 µs (0.4% duty cycle). Neither measure differed significantly between conditions (N = 14 rats). Individual points represent animals, with lines connecting paired measurements from the same animal. Statistical comparisons were performed using one-sided Wilcoxon matched-pairs signed-rank tests; ns, not significant. **b**, DS response probability and pre-cue baseline pseudolatency during control and NAc-targeted tFUS trials using a PD of 1.25 ms (5% duty cycle), showing no significant differences between conditions (N = 11 rats). Each point denotes an individual animal, and connecting lines indicate within-animal comparisons. Statistical significance was assessed using one-sided Wilcoxon matched-pairs signed-rank tests; ns, not significant. **c,** DS response latency, PI, response probability and pre-cue baseline pseudolatency were assessed during NAc-targeted tFUS at an increased acoustic pressure of 350 kPa, with all other stimulation parameters held constant. At this higher acoustic pressure, NAc-targeted tFUS significantly reduced DS response latency relative to control trials (N = 11 rats). Individual animal responses are shown as points, with lines linking paired measurements across conditions. Differences between conditions were evaluated using one-sided Wilcoxon matched-pairs signed-rank tests; ns, not significant; \**p* < 0.05.

**Extended Data Fig. 3.**
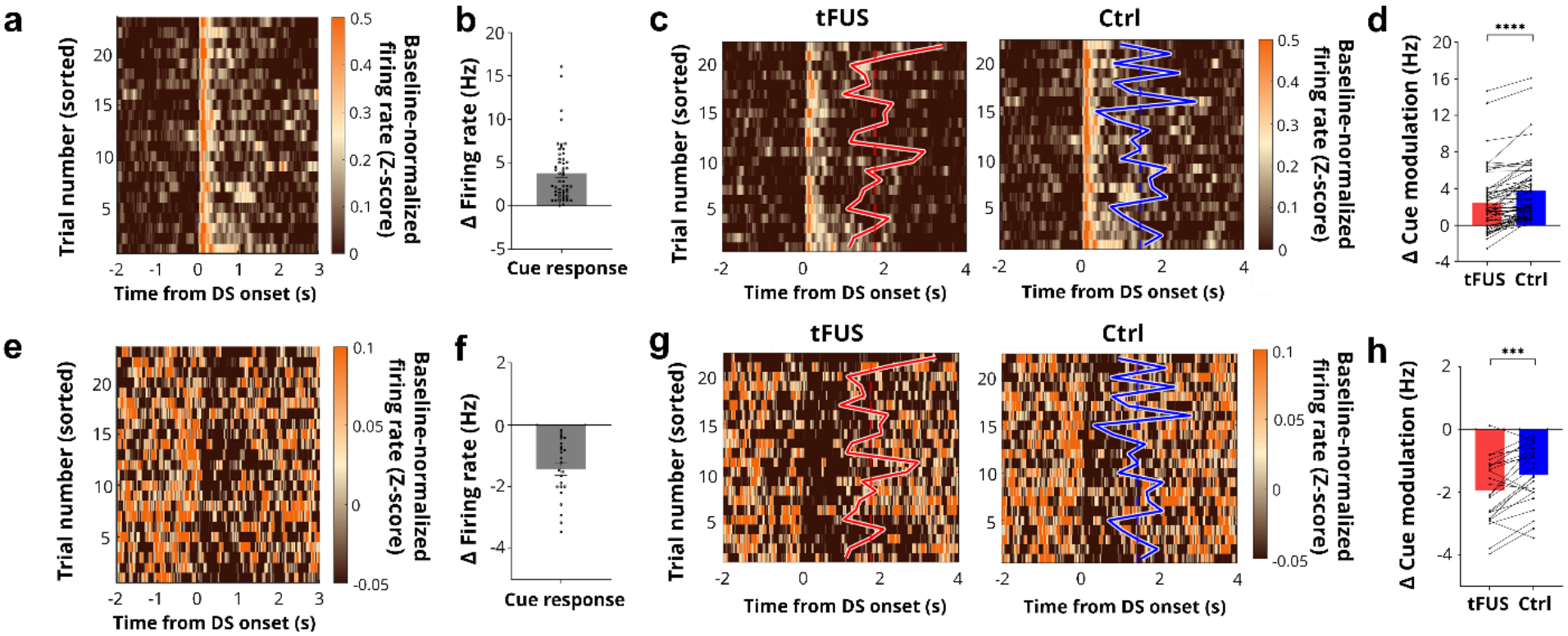
Trial-resolved and baseline-corrected NAc neuronal responses during NAc-targeted tFUS. **a**, Trial-resolved heatmap of Z-scored firing activity of cue-excited NAc neurons aligned to DS cue onset during control trials. Baseline-normalized firing activity increased following DS cue onset across trials. **b**, Firing rates of cue-excited neurons were higher during the DS cue period than during the pre-cue baseline in control trials (n = 53 cue-excited neurons). **c**, Temporal dynamics of Z-scored firing activity in cue-excited NAc neurons during control and NAc-targeted tFUS trials, shown together with behavioral response latencies. Red and blue traces indicate response latencies for individual tFUS and control trials, respectively. **d**, Δ cue modulation of cue-excited neurons was significantly reduced during tFUS trials relative to control trials. Individual points represent neurons, with lines connecting paired measurements from the same neuron (n = 53 cue-excited neurons). Statistical significance was assessed using one-sided Wilcoxon matched-pairs signed-rank test; \*\*\*\**p* < 0.0001. **e**, Trial-resolved heatmap of Z-scored firing activity of cue-inhibited NAc neurons aligned to DS cue onset during control trials, showing a consistent reduction in baseline-normalized firing activity following cue onset. **f**, Firing rates of cue-inhibited neurons were lower during the DS cue period relative to the pre-cue baseline in control trials (N = 24 cue-inhibited neurons). **g**, Temporal profiles of Z-scored firing activity in cue-inhibited NAc neurons and corresponding behavioral response latencies during control and NAc-targeted tFUS trials. Individual response latencies are indicated by red traces for tFUS trials and blue traces for control trials. **h**, Δ cue modulation of cue-inhibited neurons was significantly lower during tFUS than during control trials, reflecting enhanced cue-evoked inhibition. Each point denotes an individual neuron, with connecting lines indicating within-neuron comparisons (N = 24 cue-inhibited neurons). Paired measurements were compared using Wilcoxon matched-pairs signed-rank test; \*\*\**p* < 0.001.

**Extended Data Fig. 4.**
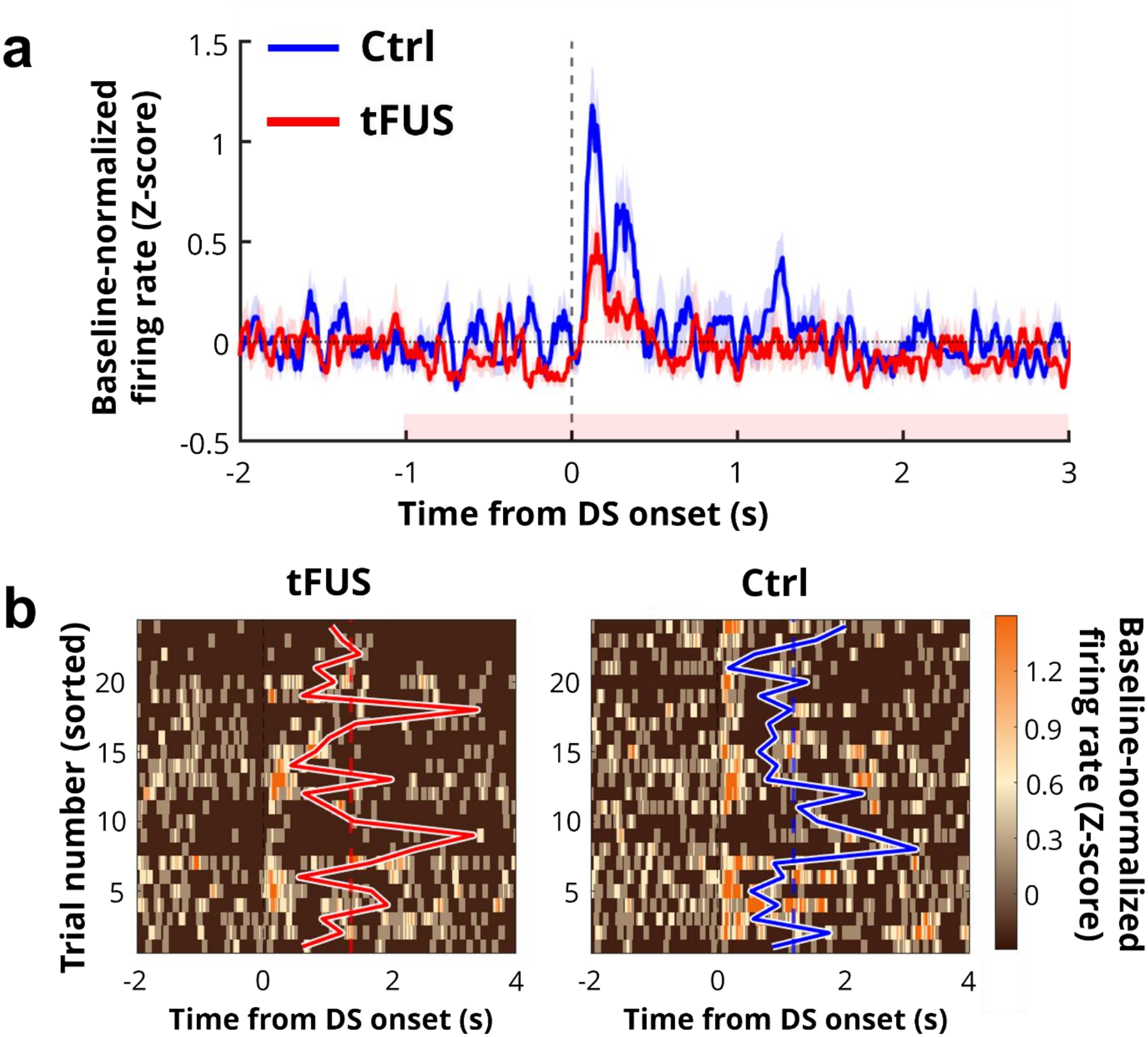
Representative NAc neuronal responses during NAc-targeted tFUS. **a**, DS cue onset-aligned Z-scored firing activity of a single cue-excited NAc neuron from a representative rat during control trials without tFUS and NAc-targeted tFUS trials. NAc-targeted tFUS reduced the baseline-normalized firing rate of this neuron relative to control trials. The red box indicates the sonication period, and shaded areas represent s.e.m. **b**, Corresponding heatmaps of Z-scored firing activity for the same neuron during all individual tFUS and control trials. Red and blue traces indicate behavioral response latencies for individual tFUS and control trials, respectively.

**Extended Data Fig. 5.**
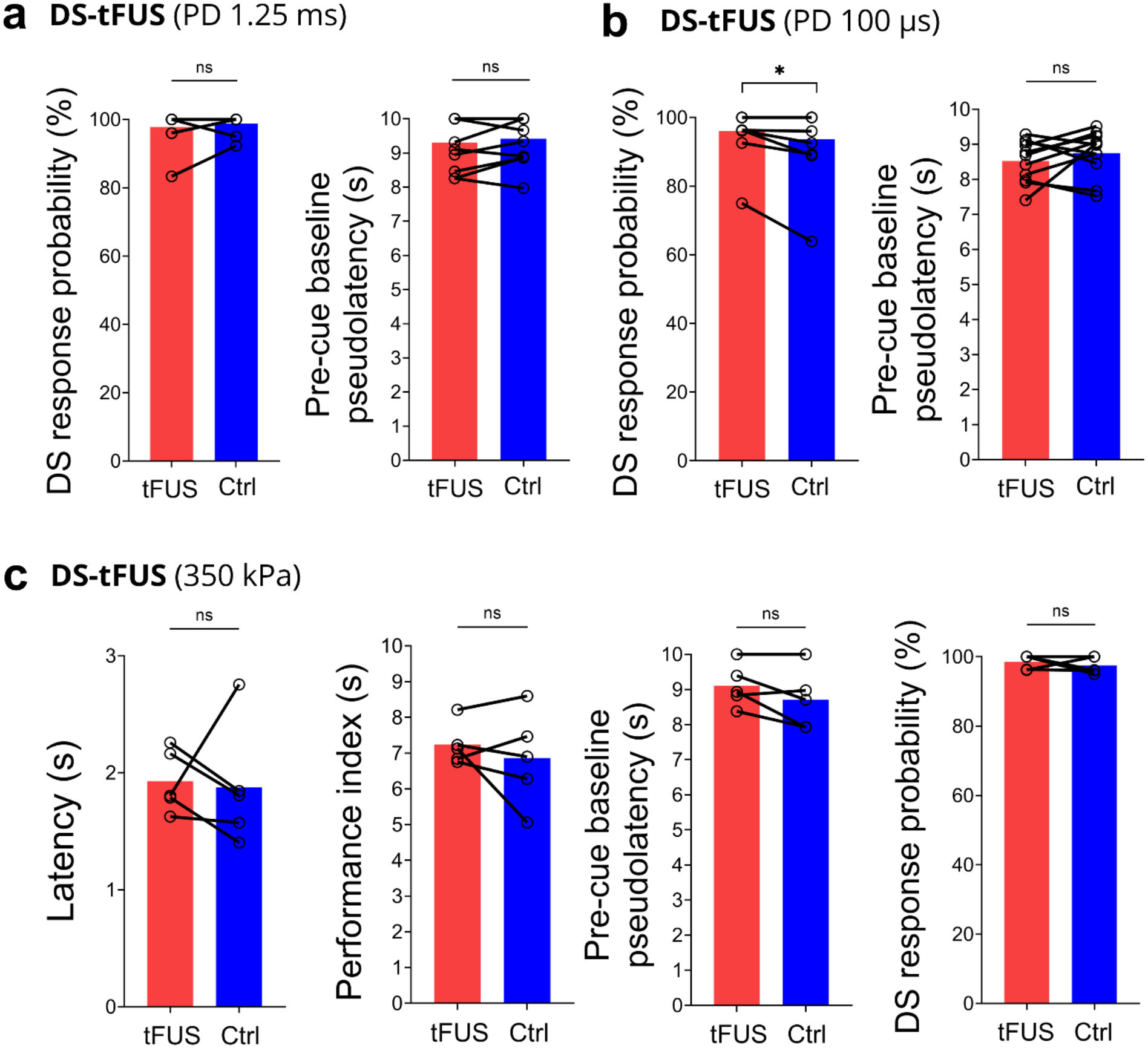
Additional behavioral response measures during VTA-targeted tFUS across stimulation parameters. **a,** DS cue response probability and pre-cue baseline pseudolatency during control trials without tFUS and VTA-targeted tFUS trials using a PD of 1.25 ms (5% duty cycle). Neither measure differed significantly between conditions (N = 12 rats). Individual points represent animals, with lines connecting paired measurements from the same animal. Control and tFUS conditions were compared using one-sided Wilcoxon matched-pairs signed-rank tests; ns, not significant. **b**, Comparison of DS cue response probability and pre-cue baseline pseudolatency between control and VTA-targeted tFUS trials using a PD of 100 µs (0.4% duty cycle). VTA-targeted tFUS significantly increased DS cue response probability, whereas no significant difference was detected in pre-cue baseline pseudolatency (N = 11 rats). Each point denotes an individual animal, with connecting lines indicating within-animal comparisons. Statistical significance was assessed using one-sided Wilcoxon matched-pairs signed-rank tests; ns, not significant; \**p* < 0.05. **c,** DS response latency, PI, response probability and pre-cue baseline pseudolatency were assessed during VTA-targeted tFUS at an increased acoustic pressure of 350 kPa, with all other stimulation parameters held constant. None of the behavioral measures differed significantly between control and tFUS trials (N = 5 rats). Individual animal responses are shown as points, with lines linking paired observations across conditions. Differences between conditions were evaluated using one-sided Wilcoxon matched-pairs signed-rank tests; ns, not significant.

**Extended Data Fig. 6.**
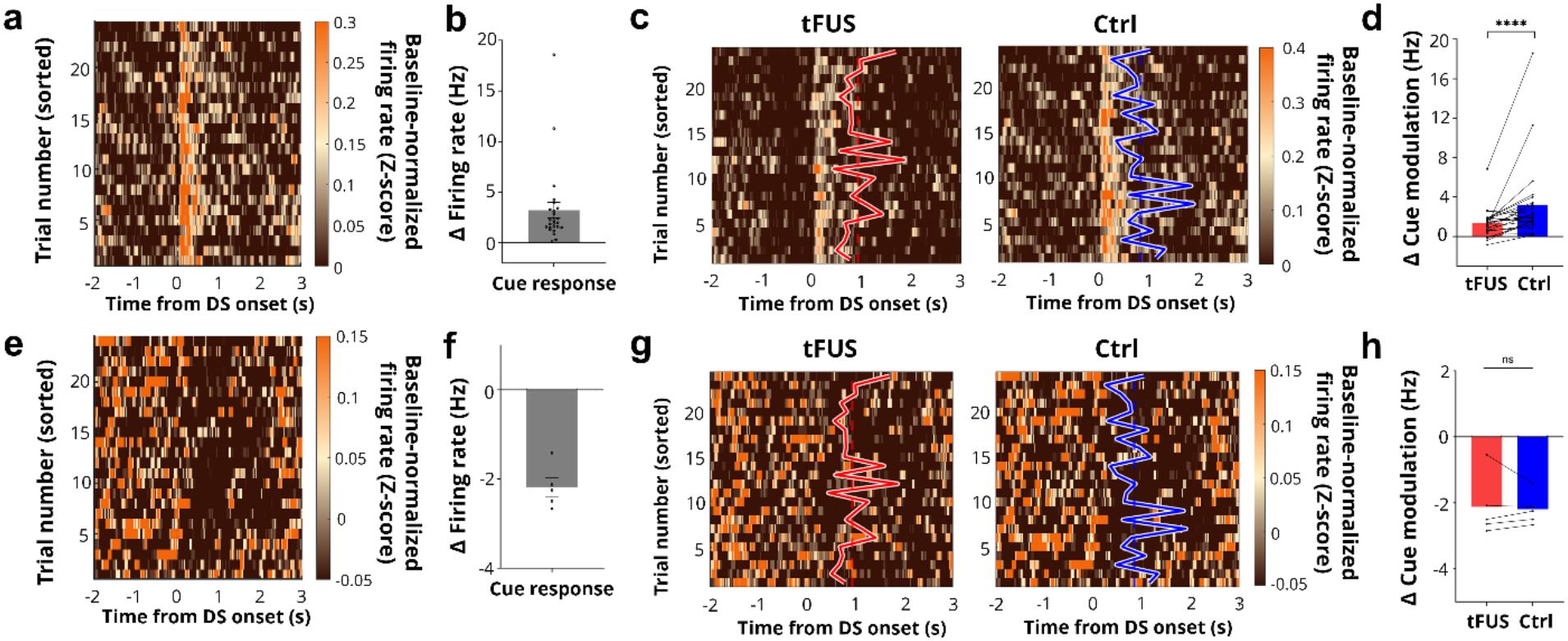
VTA-targeted tFUS suppresses cue-excited but not cue-inhibited NAc neuronal responses. **a**, Trial-resolved Z-scored firing activity averaged across cue-excited NAc neurons and aligned to DS cue onset during control trials. **b**, Comparison of pre-cue baseline and cue-evoked firing rates for cue-excited neurons during control trials. Baseline-normalized firing activity increased following DS cue onset across trials (n = 25 cue-excited neurons). **c**, Temporal dynamics of Z-scored firing activity in cue-excited NAc neurons with and without VTA-targeted tFUS, shown together with behavioral response latencies. Red and blue traces indicate response latencies for individual tFUS and control trials, respectively. **d**, Δ cue modulation of cue-excited neurons was significantly reduced during tFUS trials relative to control trials. Individual points represent neurons, with lines connecting paired measurements from the same neuron (n = 25 cue-excited neurons). Statistical significance was assessed using one-sided Wilcoxon matched-pairs signed-rank test; \*\*\*\**p* < 0.0001. **e**, Trial-resolved heatmap of Z-scored firing activity of cue-inhibited NAc neurons aligned to DS cue onset in the absence of tFUS, showing reduced baseline-normalized firing activity following DS cue onset. **f**, Firing rates of cue-inhibited neurons were lower during the DS cue period than during the pre-cue baseline in control trials (N = 5 cue-inhibited neurons). **g**, Trial-resolved profiles of Z-scored firing activity in cue-inhibited NAc neurons with and without VTA-targeted tFUS. Individual behavioral response latencies are indicated by red traces for tFUS trials and blue traces for control trials. **h**, Δ cue modulation of cue-inhibited neurons did not differ significantly between control and tFUS trials. Each point denotes an individual neuron, with connecting lines indicating paired measurements across conditions (N = 5 cue-inhibited neurons). Differences between conditions were evaluated using one-sided Wilcoxon matched-pairs signed-rank test; ns, not significant.

**Extended Data Fig. 7.**
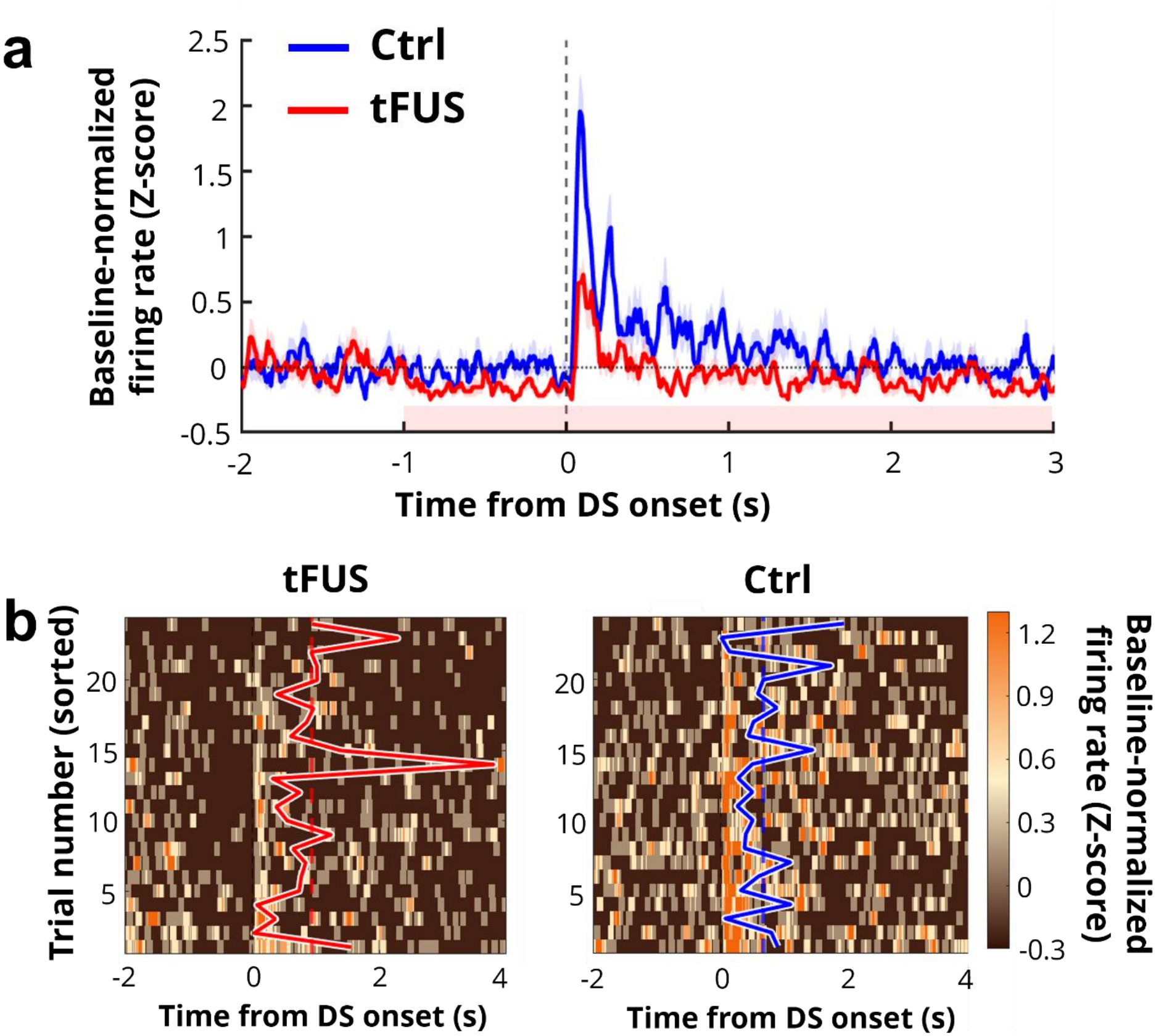
Representative NAc neuronal responses during VTA-targeted tFUS. **a,** Z-scored firing activity of a single NAc neuron from a representative rat aligned to DS cue onset during control and VTA-targeted tFUS trials. VTA-targeted tFUS suppressed baseline-normalized neuronal firing relative to control trials. The sonication period is indicated by the red box, and shading denotes the s.e.m. **b**, Corresponding heatmaps of Z-scored firing activity for the same neuron during all individual VTA-targeted tFUS and control trials. Behavioral response latencies for individual trials are indicated by red traces for tFUS and blue traces for control conditions, respectively.

**Extended Data Fig. 8.**
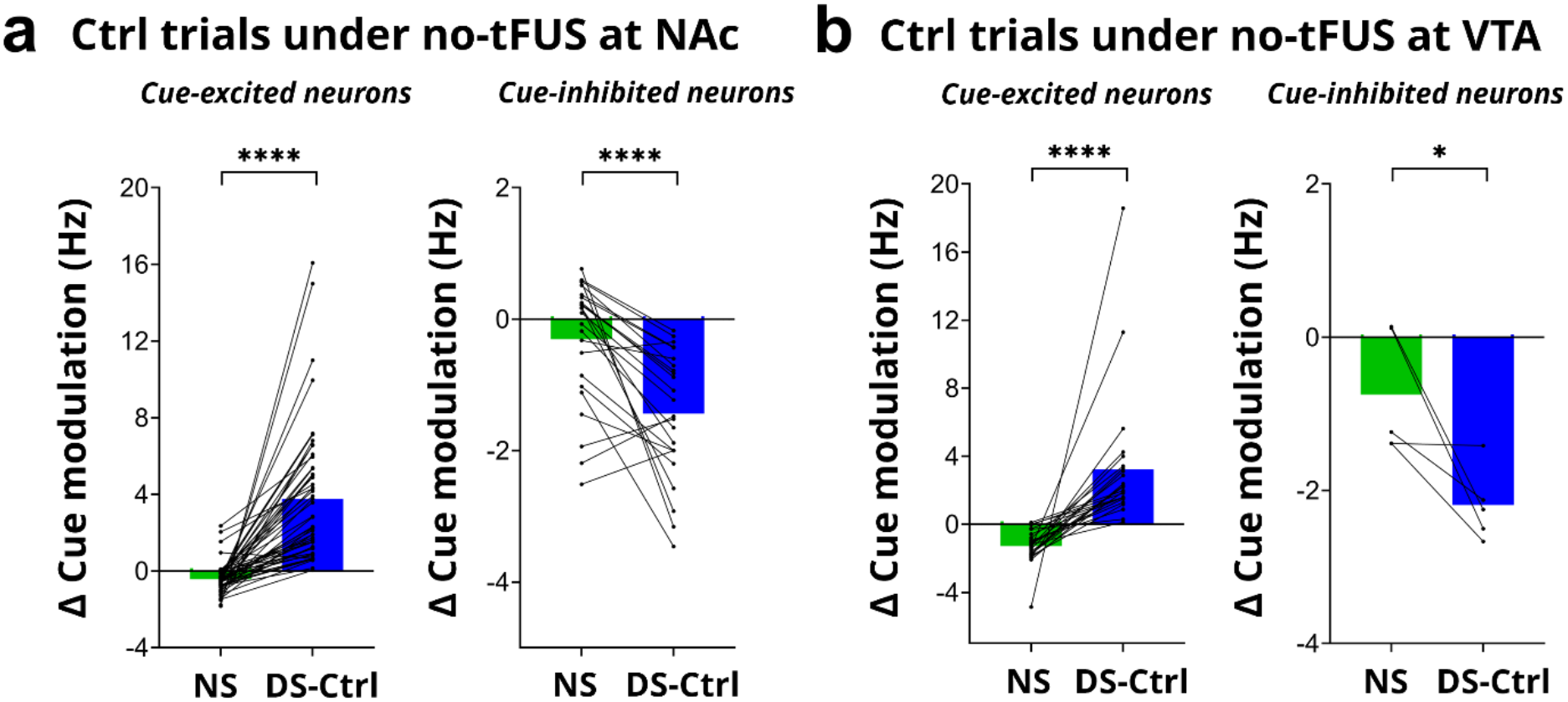
NAc neurons exhibit differential responses to reward-predictive DS cues and nonrewarded NS cues. **a**, DS cue- and NS cue-evoked NAc neuronal responses during control trials without tFUS in NAc-targeted stimulation experiments, showing greater responses to the reward-predictive DS cues than to the nonrewarded NS cues. Points represent individual neurons, and lines connect paired measurements from the same neuron. Data were obtained from N = 77 NAc neurons (53 cue-excited and 24 cue-inhibited neurons). Statistical comparisons were performed using one-sided Wilcoxon matched-pairs signed-rank tests; \*\*\*\**p* < 0.0001. **b**, Comparison of DS cue- and NS cue-evoked responses in NAc neurons during unstimulated control trials in VTA-targeted stimulation experiments, revealing stronger neuronal responses to the reward-predictive cue. Each point denotes an individual neuron, with connecting lines indicating paired responses to the two cues. Analyses included N = 30 NAc neurons (25 cue-excited and 5 cue-inhibited neurons). Differences between cue-evoked responses were assessed using one-sided Wilcoxon matched-pairs signed-rank tests; \**p* < 0.05; \*\*\*\**p* < 0.0001.

**Extended Data Fig. 9.**
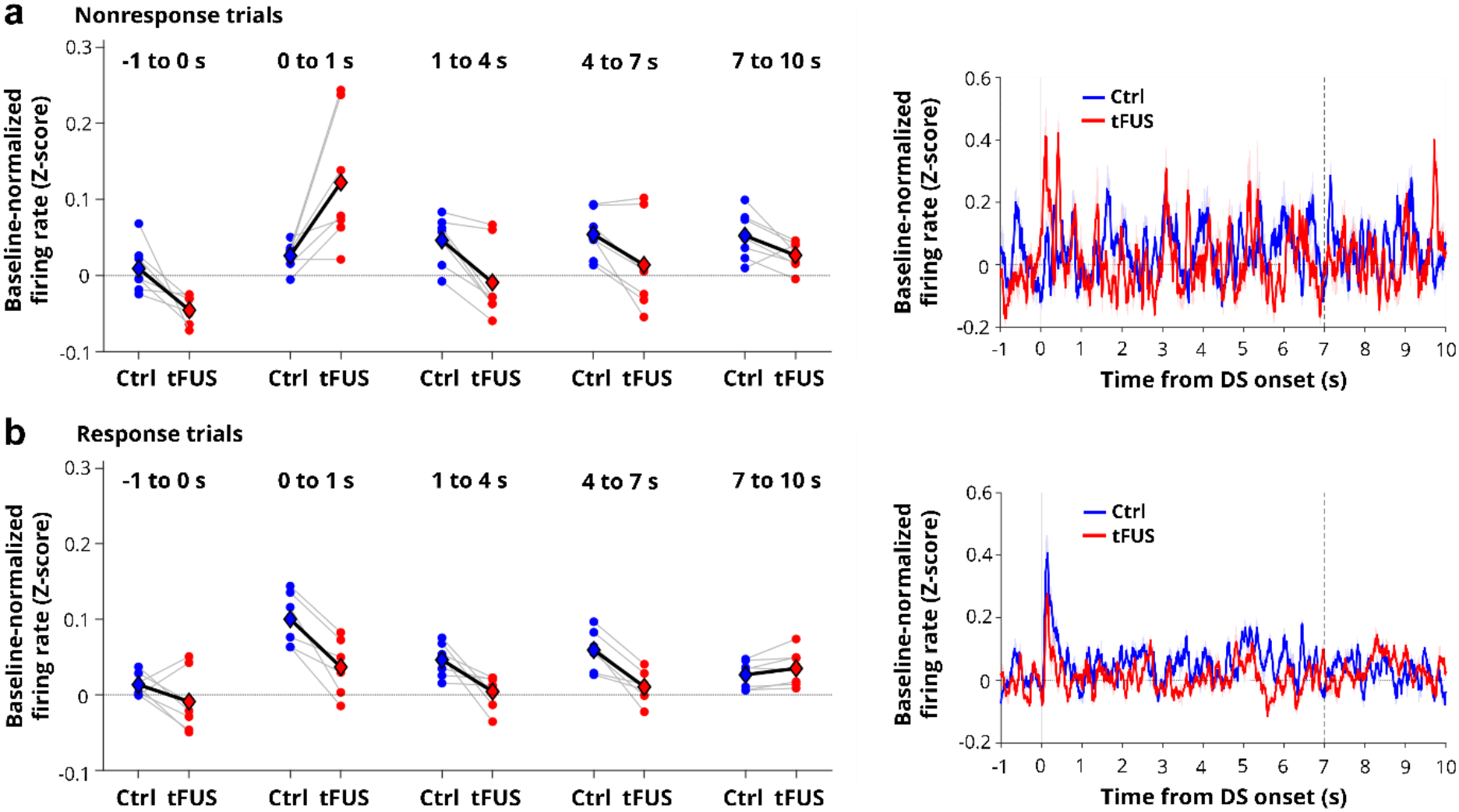
Cue-excited NAc neurons’ firing rates across response and nonresponse trials during tFUS and control (no-tFUS) conditions. **a-b**, Baseline-normalized firing rates (left) and corresponding peristimulus time histograms (PSTHs; right) of cue-excited NAc neurons (N = 7 neurons) from a representative rat during **a**, nonresponse and **b**, response trials. Firing rates were quantified across 5 temporal windows: the pre-cue stimulation period (−1 to 0 s), early cue period (0 to 1 s), subsequent cue periods during tFUS (1 to 4 s and 4 to 7 s), and the remaining cue period following stimulation termination (7 to 10 s). Blue and red circles represent mean normalized firing rates of individual neurons during control and tFUS trials, respectively, with gray lines connecting paired measurements from the same neuron. Diamonds and black lines denote population means. PSTHs show mean normalized firing rates ± s.e.m. across neurons. Solid and dashed vertical lines indicate DS cue onset and tFUS termination, respectively. Firing rates were Z-scored relative to the pre-stimulation baseline (−2.01 s to −1.01 s relative to DS cue onset).

